# Hybrid ancestry predicts survival, growth allocation, and ectomycorrhizal colonization of cottonwood cuttings under drought and well-watered conditions

**DOI:** 10.64898/2026.12.12.773538

**Authors:** Beatrice M. Bock, Elena A. Schaefer, Maya Scull, Hillary F. Cooper, Arthur Keith, Gerard J. Allan, Kevin R. Hultine, Christopher E. Doughty, Thomas G. Whitham, Catherine A. Gehring

## Abstract

**Premise:** Riparian restoration often propagates cottonwoods from cuttings, and their establishment may depend on how this perennial stock divides growth and resources among shoots, roots, and root-associated fungi. We asked how host ancestry and drought affect survival, biomass allocation, leaf retention, and root fungal colonization, and whether drought changes colonization-growth relationships.

**Methods:** We grew 574 cuttings from 43 donor trees of *Populus fremontii*, *P. angustifolia*, and their hybrids for 12 weeks in a greenhouse under factorial drought, inoculation, and soil-legacy treatments. We analyzed each donor tree’s genetic Fremont ancestry (0–100%) as a continuous predictor and scored root colonization by arbuscular mycorrhizal (AMF), ectomycorrhizal (EMF), and dark septate endophytic (DSE) fungi.

**Key results:** Survival declined with increasing Fremont ancestry (predicted 94% to 84% well-watered, 83% to 61% under drought), without an intermediate peak suggestive of hybrid vigor. Fremont ancestry shifted new growth from stems mainly to leaves without reducing total growth. Drought reduced survival and total growth and raised the odds of complete leaf loss fivefold. Ectomycorrhizal colonization declined with Fremont ancestry (predicted 40% to 28%), AMF and DSE colonization did not, and drought neither affected colonization nor consistently changed how colonization related to growth.

**Conclusions:** Donor-tree ancestry predicted cottonwood survival, growth, biomass allocation, and relationships with root-associated fungi, relationships that did not change with short-term drought. These results suggest that recording donor-tree ancestry could help restoration programs match planting stock to site conditions.

## Main

Foundation species define community structure by creating locally stable conditions for other species and modulating fundamental ecosystem processes (Dayton, 1972; Angelini et al., 2011). Root-associated fungi also alter the growth and survival of foundation species, contributing to ecosystem stability (Friesen et al., 2011; Emery and Rudgers, 2013). Understanding interactions between foundation species and root-associated fungi is increasingly important because droughts that precede tree mortality have increased in duration and intensity, especially in dry biomes such as the American Southwest (Swaty et al., 2004; Gehring et al., 2014a; Bennett and Classen, 2020; Gazol et al., 2025; Rodman et al., 2025). Although arbuscular mycorrhizal fungi (AMF) and ectomycorrhizal fungi (EMF) are often predicted to enhance drought tolerance and nutrient acquisition (Smith and Read, 2008; Lehto and Zwiazek, 2011; Augé et al., 2015), the functional distinctions between fungal guilds remain unclear because many predicted benefits overlap and most plants form associations with one type of mycorrhizal fungus and not the other. This is unlike many *Populus* spp., which are “dual-mycorrhizal” and form associations with both AMF and EMF, in addition to other root-associated fungi like dark septate endophytes (Teste et al., 2020). Ectomycorrhizal associations may better maintain host photosynthesis under stress, but the high carbon demand of these fungi may also impose a metabolic burden, particularly for young plants in stressful habitats (Colpaert et al., 1996; Nehls et al., 2007, 2010; Moeller et al., 2014; Tedersoo and Bahram, 2019). Dark septate endophytes (DSEs) are facultative root colonizers with effects ranging from mutualistic to parasitic depending on host identity and environmental conditions (Jumpponen and Trappe, 1998; Newsham, 2011; Mandyam and Jumpponen, 2015, 2026).

Dual-mycorrhizal taxa like *Populus* provide an opportunity to test whether these guilds have distinct relationships with host performance, particularly under environmental stress where their relative costs and benefits may diverge (Gehring et al., 2006; Teste et al., 2020; Shi et al., 2026). Natural hybridization also generates a continuum of host genotypes whose effects on fungal guilds and plant performance remain largely unexplored.

In addition to the scientific interest of *Populus* spp., many of them face imminent threats to their habitats. Establishment is a major demographic bottleneck for cottonwoods (Rood et al., 2003, 2005), so the choice of planting stock is a central restoration decision. One hypothesis for selecting planting stock is that hybrid plants may be superior by combining fitness traits of both parents at early life stages (Schweitzer et al., 2002). Fungal partners could potentially enhance this fitness superiority, although young plants may also respond to fungal partners differently than older plants (Kearsley and Whitham, 1989, 1998; Nash et al., 2025). Previous work has mostly examined fungal benefits and hybrid ancestry effects separately and has rarely assessed how they interact under water stress. Riparian restoration in the southwestern United States commonly propagates cottonwoods from cuttings or poles of local trees (Dreesen et al., 2002), so the traits and root symbionts of this planting stock may affect early survival. Tamarisk (*Tamarix* spp.) has invaded many of these riparian systems and may disrupt cottonwood mycorrhizal mutualisms (Meinhardt and Gehring, 2012), so the soils that receive this stock can also differ. How establishing plants allocate new growth among roots, stems, and leaves also matters because roots supply water whereas stems and leaves support height growth and light capture (Poorter et al., 2012). Root:shoot ratios are often used to summarize this balance (Miller, 1986), but this ratio can rise without any added root growth for plants that drop their leaves under drought.

Plant-fungal associations often operate along a mutualism-parasitism continuum, where the balance of costs and benefits to the host depends on resource availability (Johnson, 2010; Hoeksema and Bruna, 2015; Johnson et al., 2015). Under carbon limitation, mycorrhizal associations may shift from beneficial to costly for the host plant because the relative cost of carbon becomes higher (Johnson et al., 2015). Under drought, fungi can improve host water relations through increased stomatal conductance and altered aquaporin activity (Duan et al., 1996; Augé et al., 2015), but these benefits may be offset by carbon costs, especially when photosynthesis is limited by drought (Flexas et al., 2004; Nehls et al., 2010).

Cottonwoods (*Populus fremontii* S.Watson (Fremont cottonwood), *P. angustifolia* E.James (narrowleaf cottonwood), and others) are foundation trees that structure riparian ecosystems throughout western North America (Whitham et al., 2003, 2020; Bangert et al., 2008; Cushman et al., 2014; Hultine et al., 2020). As foundation species, cottonwoods exhibit heritable extended phenotypes that influence associated communities (Shuster et al., 2006; Allan et al., 2012). These communities include those residing in the soil, with cottonwood genotype explaining up to 78% of the variation in soil microbial biomass (total phospholipid fatty acids) and 70% of the variation in microbial community composition among narrowleaf genotypes (Schweitzer et al., 2008). *Populus* hybridizes extensively, producing natural hybrid zones that allow investigation of genetic control over fungal associations (Floate et al., 2016; Simon et al., 2020). Cottonwood hybridization also shapes a much wider community from pathogens to arthropods and vertebrates (Whitham et al., 1999; Busby et al., 2013; Jarvis et al., 2017), and tree genotype links aboveground and belowground communities by mediating covariance among these communities (Lamit et al., 2015).

Hybridization is a major pathway for the formation of new species in diverse lineages and has driven rapid evolution in *Populus* (Peñalba et al., 2024; Hord et al., 2025). In the American Southwest, *P. fremontii* hybridizes with *P. angustifolia* along elevation gradients, producing hybrid complexes with varying parental ancestry (Fischer et al., 2007; Hersch-Green et al., 2014; Evans et al., 2015; Cooper et al., 2022; Scull et al., 2025). Individuals from these hybrid zones can be classified into distinct cross types (hybrid classes) based on their genetic composition. Hybridization in *Populus* alters microbial community composition (Cregger et al., 2018) and root-colonizing fungi (Gehring et al., 2014b; Lamit et al., 2021), although how these shifts affect host performance is unclear.

Using cuttings from six *P. fremontii* × *P. angustifolia* hybrid complexes, we addressed four questions about how host ancestry, drought, and root-associated fungi shape establishment of a perennial foundation tree, linking aboveground growth to belowground allocation and root symbionts. First (Q1), we asked whether survival and growth change steadily along the ancestry gradient or peak at intermediate ancestry, as expected if hybrids outperform their parental species under drought (hybrid vigor, or heterosis). Hybrid vigor is predicted to increase fitness under environmental stress (Whitham et al., 1999), but heterosis can manifest differently across performance traits (growth vs. survival) and environmental contexts (Holá et al., 2017; Luo et al., 2023). Second (Q2), we asked whether ancestry and drought shift how new growth is divided among roots, stems, and leaves. We expected drought to increase allocation to roots and to cause leaf loss, and for allocation to differ among parental species.

Third (Q3), we asked whether host ancestry and drought shape root fungal colonization. We predicted that they would interact, with drier conditions favoring AMF over EMF. We expected this because plant genotype explains substantial variation in microbial communities (Schweitzer et al., 2008; Lamit et al., 2021), and EMF may be more sensitive to drought (Gehring et al., 2006). Fourth (Q4), we asked whether drought changes how fungal colonization relates to plant performance. The mutualism-parasitism continuum provides two competing predictions. Under drought, fungi could either buffer host stress through improved water relations or become costly when drought-limited photosynthesis cannot meet their carbon demands.

## MATERIALS AND METHODS

### Plant material and experimental design

We collected *Populus fremontii* × *P. angustifolia* hybrid-complex cuttings from six intact natural riparian systems along an elevational gradient of approximately 1104 to 2184 m in southeastern Utah, Arizona, and western New Mexico between December 2020 and March 2021 (Appendix S1). We took cuttings (stems cut at the base of a small branch with a terminal bud) from 43 donor trees (genotypes) of known ancestry before leaf flush. Cuttings were transported to a greenhouse at Northern Arizona University in Flagstaff, Arizona, where they were trimmed, coated with Rhizopon AA rooting hormone (Rhizopon B.V., Hazerswoude-Rijndijk, South Holland, the Netherlands), and placed into 0.16 L D-16 pots (Stuewe and Sons, Tangent, Oregon, USA) with Cornell peat mix (1:1:1 sphagnum peat moss: horticultural perlite: coarse vermiculite). Cuttings rooted in these pots for roughly four to seven months depending on collection date until July 2021. They were then transplanted into treatment soil (see below). The 574 cuttings came from 18 narrowleaf, 16 Fremont, and 9 hybrid donor trees (four F , two backcrosses to narrowleaf, and three backcrosses to Fremont), and both parental species were represented in each of the six populations (Appendix S1). We classified plants into five cross types using Q-score analysis (Scull *et al*., 2025). Donor trees were genotyped at 10 microsatellite loci, and ancestry was estimated in Structure v2.2 (K = 2, the most likely number of clusters by the Evanno method; Evanno et al., 2005; Scull et al., 2025) following the same methods (Pritchard et al., 2000; Falush et al., 2003). Each donor tree’s Q-score gives its proportion of ancestry from the narrowleaf genetic cluster. We calculated percent Fremont ancestry as (1 – Q) × 100 and assigned plants to five cross types: Fremont (more than 90% Fremont ancestry), backcross to Fremont (60–90%), F hybrid (40–60%), backcross to narrowleaf (10–40%), and narrowleaf (less than 10%). We use “predominantly Fremont” and “predominantly narrowleaf” ancestry to describe the direction of continuous ancestry effects.

We used a factorial design with three treatments, with drought as the primary treatment of interest: (1) drought treatment (watering every fourth day versus every other day for approximately nine weeks, beginning three weeks after transplanting into treatment soil); (2) soil legacy, with tamarisk-impacted versus cottonwood-dominated soil from Agua Fria National Monument; and (3) mycorrhizal inoculation, with four levels (control, EMF, AMF, and dual). Racks of 6**–**8 rooted cuttings of the same watering treatment were placed randomly on greenhouse benches and rotated periodically. Rooted cuttings were placed under a 17-h photoperiod with supplemental lighting and watered every other day to saturation until drought treatment initiation. The average greenhouse temperature was 20°C and average relative humidity was approximately 40%, and photosynthetically active radiation at noon on a cloud-free day averaged 600 µmol·m ²·s ¹ across the greenhouse bench. Soil moisture was not measured.

### Fungal inoculation and soil treatments

To culture the EMF and AMF inoculum, field soil containing both mycorrhizal types was collected from a natural population of *P. fremontii* at Wet Beaver Creek, Arizona, USA (34°39′48.6″N, 111°43′09.4″W) in December 2020 (following the methods of Meinhardt and Gehring, 2012). Field soil was mixed with Turface (Profile Products, Buffalo Grove, Illinois, USA) and used to propagate AMF on *Allium porrum* L. and *Tagetes patula* L. and EMF on *Pinus ponderosa* Douglas ex C. Lawson in 19**-**L tubs.

In July 2021, after roots developed, cuttings were transferred to larger 0.65 L D**-**40 pots (Stuewe and Sons, Tangent, Oregon, USA), each filled with a 1:1 mix of play sand and sterilized treatment soil (cottonwood-dominated or tamarisk legacy). We included a soil**-**legacy treatment because tamarisk (*Tamarix* spp.) has invaded many southwestern riparian systems and may disrupt cottonwood mycorrhizal mutualisms (Meinhardt and Gehring, 2012; Markovchick et al., 2024). Tamarisk legacy soil was collected from Agua Fria National Monument where *Tamarix* was growing along the riverbank. Control (cottonwood**-**dominated) soil was collected from the same location where there was no evidence of *Tamarix* and instead live *P. fremontii* were present. The soil mixture was steam sterilized at 95°C for 48 h, so the treatment tested non-biological legacy effects (e.g., chemical or structural changes), not legacy-associated microbes. For the inoculum treatment, inocula were not sterilized. One of the following inoculation treatments was applied to each pot: (1) Control, no inoculum added; (2) EMF, 0.25 g chopped *P. ponderosa* ectomycorrhizal roots (after two rinses with water); (3) AMF, 0.25 g chopped arbuscular mycorrhizal fine roots of *A. porrum* and *T. patula*; and (4) dual, equal parts of treatments (2) and (3) for a total of 0.5 g.

Background colonization by all three guilds occurred in every inoculation treatment including controls (Appendix S2) and did not differ between watering treatments (Appendix S3), so the inoculation treatments did not create presence-absence contrasts. In control plants, background colonization was mainly by EMF (median 32%, range 6–60%), whereas AMF colonization was low (median 1%) and absent from half of the controls. The inoculation treatments did widen the range of colonization intensity among plants, which was the predictor of interest in our analyses. We therefore analyzed colonization as a continuous measure across all plants and included inoculation category and soil legacy in every model as covariates or random effects, so that colonization-performance associations reflect variation in colonization within rather than between inoculation treatments. To test whether background colonization of controls influenced our results, we repeated the main colonization analyses without control plants, and the results remained consistent (Appendix S4).

### Measurements

#### Fungal colonization

We assessed percent colonization for AMF, EMF, and DSEs following Grand and Harvey (1982) and McGonigle et al. (1990). First, EMF colonization was measured by counting colonized and non-colonized living root tips at grid-line intersections, distinguished by their morphology (presence of a fungal mantle and emanating hyphae) under a dissecting microscope at 40×. After scoring for EMF, roots were cleared for 24-72 h (duration depending on the melanization of roots) in 10% KOH then stained with 0.5% Trypan blue for visualizing internal fungal structures. Arbuscular mycorrhizal fungi and DSEs were then measured simultaneously using approximately 10 segments (1 cm each) of root mounted on glass slides, which were observed using a compound microscope at 200× magnification. Arbuscular mycorrhizal fungi were identified by coenocytic, wide-diameter hyphae, arbuscules, and vesicles. Dark septate endophytes were identified by melanized, septate hyphae, and microsclerotia. Colonization by all three guilds was quantified using the grid-line intersect method with approximately 100 intersections per sample. All three guilds were scored on 78 surviving plants, selected at random from 37 genotypes (29 narrowleaf, 7 backcross-to-narrowleaf, 10 F , 6 backcross-to-Fremont, and 26 Fremont plants). Colonization by EMF alone was scored on 88 additional plants and AMF and DSEs alone on 13 (Appendix S2). We used these partial scores to test whether the EMF results held on all EMF-scored plants (165 of the 166 scored; one lacked an initial cutting diameter).

#### Plant biomass, survival, and stomatal conductance

We measured the dry mass of leaves, stems, and roots separately after oven-drying at 65°C to constant mass. We measured growth as new stem biomass and as total new biomass. New stem biomass was the dry mass of stem growth produced during the experiment. Total new biomass was the sum of new stem, leaf, and root dry mass. At harvest, all leaves were removed, and new stem growth was separated from the original cutting at the bud scars. Each separated component was dried and weighed separately. We focused on new growth because it accounts for initial size differences among cuttings, including systematic differences among cross types.

Additionally, we measured the basal stem diameter of each cutting at the beginning of the experiment (hereafter, initial cutting diameter) and included it as a covariate in all models because of its strong influence on biomass. We also tracked survival throughout the experiment and recorded mortality for each cutting. Growth analyses included only plants recorded alive at harvest. Plants with no leaves at harvest were assigned a leaf mass of 0 g. Leaves shed before harvest were not collected, so leaf mass and total new biomass exclude leaves lost during the experiment. Fresh root data were collected before a subsample was removed for colonization scoring, and the subsample was not included in the dried root mass. The subsample was not weighed, but comparing the dry:fresh root mass ratios of scored and unscored plants suggests that it averaged about 15% of root mass (medians of 17% in well-watered plants and 8% in drought plants). For the plants whose roots were examined for colonization, we estimated root dry mass as whole-root fresh mass multiplied by the dry:fresh ratio of plants without a subsample removed (predicted from ancestry and drought; mean 0.13, n = 116). These 116 plants were not a random subset because fresh root mass was recorded more often for drought plants and those with predominantly Fremont ancestry. For this reason, we also report results with measured root mass only and with one pooled ratio.

We measured stomatal conductance with a LI-600 porometer (LI-COR, Lincoln, Nebraska, USA) on the adaxial and abaxial surfaces of three leaves on each of 205 plants, around midday at the end of a watering cycle and after the next watering. We took both readings on four pairs of dates between 8 and 26 September 2021 (details in Appendix S5). Plants were chosen at random for a separate study whose design did not consider the watering treatment, so drought and well-watered plants were measured unevenly across dates, and the number measured was limited by the time available for sampling given the shared nature of the instrument.

### Statistical approach

All analyses were conducted in R (v4.6.1, R Core Team, 2026). Mixed models were fit with lme4 (v2.0-6) (Bates et al., 2015) and lmerTest (v3.2-1) (Kuznetsova et al., 2017), with Satterthwaite degrees of freedom, and ancestry slopes for each fungal guild were estimated with emmeans (v2.0.4) (Lenth and Piaskowski, 2026). The colonization sensitivity model was fit with nlme (v3.1-169) (Pinheiro and Bates, 2000; Pinheiro et al., 2026), mass fractions were modeled with glmmTMB (v1.1.15.2) (Brooks et al., 2017; McGillycuddy et al., 2025), and PERMANOVAs were run with vegan (v2.7-6) (Oksanen et al., 2026). Unless otherwise noted, each analysis used one core model. Its fixed effects were percent Fremont ancestry (continuous, 0-100%), as linear and quadratic terms crossed with drought, and initial cutting diameter, inoculum category, and soil legacy as covariates. The quadratic term, centered at 50% (the parental midpoint), tests for a peaked, F_1_-like pattern. Its random effects were intercepts for population and for donor-tree genotype within population. Because cuttings from the same donor tree share a genotype and an ancestry value, the genotype intercept means that ancestry effects were evaluated against variation among genotypes rather than among individual cuttings. When the ancestry × drought terms were not significant, we refit reduced models without them to estimate main effects. Drought effects at 0%, 50%, and 100% Fremont ancestry were estimated as contrasts from the fitted models. Appendix S6 lists every analysis with its response, error family, departures from the core model, and sample size (Table S6.1), and the reasons plants were excluded (Table S6.2). The paragraphs below describe only those departures.

Claude Opus 5.5 was used to assist in code writing, repository organization, and checking reported statistics against code outputs. All large language model-assisted code and outputs have been verified by the authors.

#### Colonization structure

We used PERMANOVA (adonis2, vegan package) to test whether multivariate fungal colonization (AMF, EMF, DSE) varied with cross type (categorical: narrowleaf, F hybrid, Fremont; 65 plants from 33 genotypes, with the 13 backcross plants excluded), drought treatment, and soil legacy, using Euclidean distance. We repeated the test with continuous ancestry on all 78 plants. Because adonis2 cannot permute whole genotypes when they contribute unequal numbers of cuttings, we computed the same marginal pseudo-F statistics with a custom permutation test matched to the design (4999 permutations), in which ancestry (or cross type) was permuted among genotypes within populations, population among genotypes, and drought and soil treatments among cuttings within genotypes. Population was included as a fixed term because PERMANOVA does not accommodate random effects.

#### Colonization and ancestry

We tested whether colonization varied with host ancestry in one linear mixed model (lmerTest package) in which each plant contributed one colonization value per guild. Fixed effects were Fremont ancestry × fungal type (AMF, EMF, DSE) × drought and initial cutting diameter × fungal type, with soil legacy as a covariate. Unlike the core model, inoculum category was included as a random intercept, alongside population, genotype, and plant. As a sensitivity check, we refit this model with nlme, with inoculum as a fixed effect, allowing residuals of the three fungal types to be correlated within each plant and to have separate variances for each fungal type.

#### Colonization and growth

To ask whether drought changes how colonization relates to growth (Q4), we added the three colonization measures (each z-scored) and their interactions with drought to the reduced new stem biomass model, which kept linear and quadratic ancestry as main effects. We fit the same terms to log total new biomass and to the log ratio of root to new stem mass.

#### Growth and allocation

We modeled the log of new stem biomass and log of total new biomass with the core model and located the fitted new-stem peak with a parametric bootstrap (2000 simulations; bootMer in lme4). To separate the amount of new growth from its allocation, we modeled the log ratio of root to new stem mass, which shed leaves do not affect, the log root:shoot ratio (root mass relative to leaf plus new stem mass), and the stem, leaf, and root mass fractions of total new biomass, using ordered beta GLMMs for the fractions because they allow exact zeros. Because shed leaves were not collected, we also modeled the log ratios of root and of leaf to new stem mass among plants that kept their leaves and modeled the probability that a plant had no leaves at harvest with a binomial GLMM. To test inoculation, we added inoculum × drought to the reduced survival, new stem biomass, and total new biomass models and, for new stem and total new biomass, compared each inoculum with the control within each watering treatment using Dunnett-type contrasts (trt.vs.ctrl in emmeans). We also report Holm-adjusted P values across all 18 such contrasts for new stem biomass and for total new biomass with estimated and with measured root mass.

#### Survival analysis

Survival was modeled as a binary response with a binomial GLMM (lme4 package) that departed from the core model by having population as a fixed effect, with genotype as the only random intercept. Treating population as a random intercept instead gave the same conclusions (linear ancestry P = 0.004; drought P < 0.001; ancestry × drought P = 0.79).

#### Stomatal conductance

We modeled log conductance for each plant on each measurement day using the core model, retaining only the linear ancestry × drought interaction (with the quadratic term included as a main effect) and adding fixed effects for the pair of measurement dates and whether the reading was taken at the end of a watering cycle or after watering. We also included a random intercept for plant to account for repeated measurements. Because measurement dates were confounded with watering treatment and ancestry, we fit the model of plant means to only the 56 plants measured on the one pair of dates that included both drought and well-watered plants.

In a separate analysis, we tested whether conductance was related to EMF colonization or root mass fraction, including the pair of measurement dates as a covariate (Appendix S5). These analyses included all 71 plants with both conductance and colonization data (70 for root mass fraction), regardless of measurement date.

#### Robustness checks

Because racks held plants of one watering treatment and rack identity was not recorded, we referred the drought tests for survival, total new biomass, and leaf loss to a t distribution with degrees of freedom set by the approximate number of racks (about 80) minus two, rather than by the number of plants. To check whether conditioning on survival biased the growth estimates, we refit the growth models with each plant weighted by the inverse of its predicted probability of survival from the survival model. For the colonization-biomass model, we checked for outliers and influential plants with a Bonferroni test of conditional studentized residuals and with Cook’s distance (criteria: adjusted P < 0.05 or distance > 1), and we refit the model leaving out each plant in turn. No plant met either criterion, so all plants were retained. Because the genotype and plant variance components of the colonization model were estimated at zero, we checked the EMF ancestry slope with Kenward-Roger degrees of freedom and with a model of one mean per genotype. We also refit the colonization model with inoculum as a fixed effect crossed with fungal type. We repeated the EMF analyses on all 165 EMF-scored plants and the main colonization analyses without control plants (Appendix S4). We repeated each allocation model with measured root mass only (Appendix S7) and, for the root mass fraction and root:shoot models, with root dry mass estimated from one pooled dry:fresh ratio. We refit the new stem, total new biomass, and allocation log-ratio models excluding one Fremont plant that only had 0.001 g of new stem mass. Finally, we counted the quadratic terms tested across all models (28: 26 quadratic main effects and 2 quadratic × drought interactions) so that any single quadratic result could be judged against the number tested.

## RESULTS

### Ancestry shapes survival and allocation of new growth, and drought reduces survival, growth, and leaf retention

Survival declined linearly with increasing Fremont ancestry (β = **–**0.0112, z = **–**3.14, P = 0.002), with no peak at intermediate (F -like) ancestry (quadratic term, β = 0.000025, z = 0.13, P = 0.89). Predicted survival (Figure 1A) fell from 94% to 84% between 0% and 100% Fremont ancestry under well**-**watered conditions and from 83% to 61% under drought. In the reduced model, drought reduced survival (β = –1.205, z = –5.04, P < 0.001), with 86.4% of well-watered and 69.1% of drought plants surviving. Drought did not interact with ancestry to affect survival (linear and quadratic ancestry × drought terms, P = 0.92 and P = 0.51).

**Figure 1.**
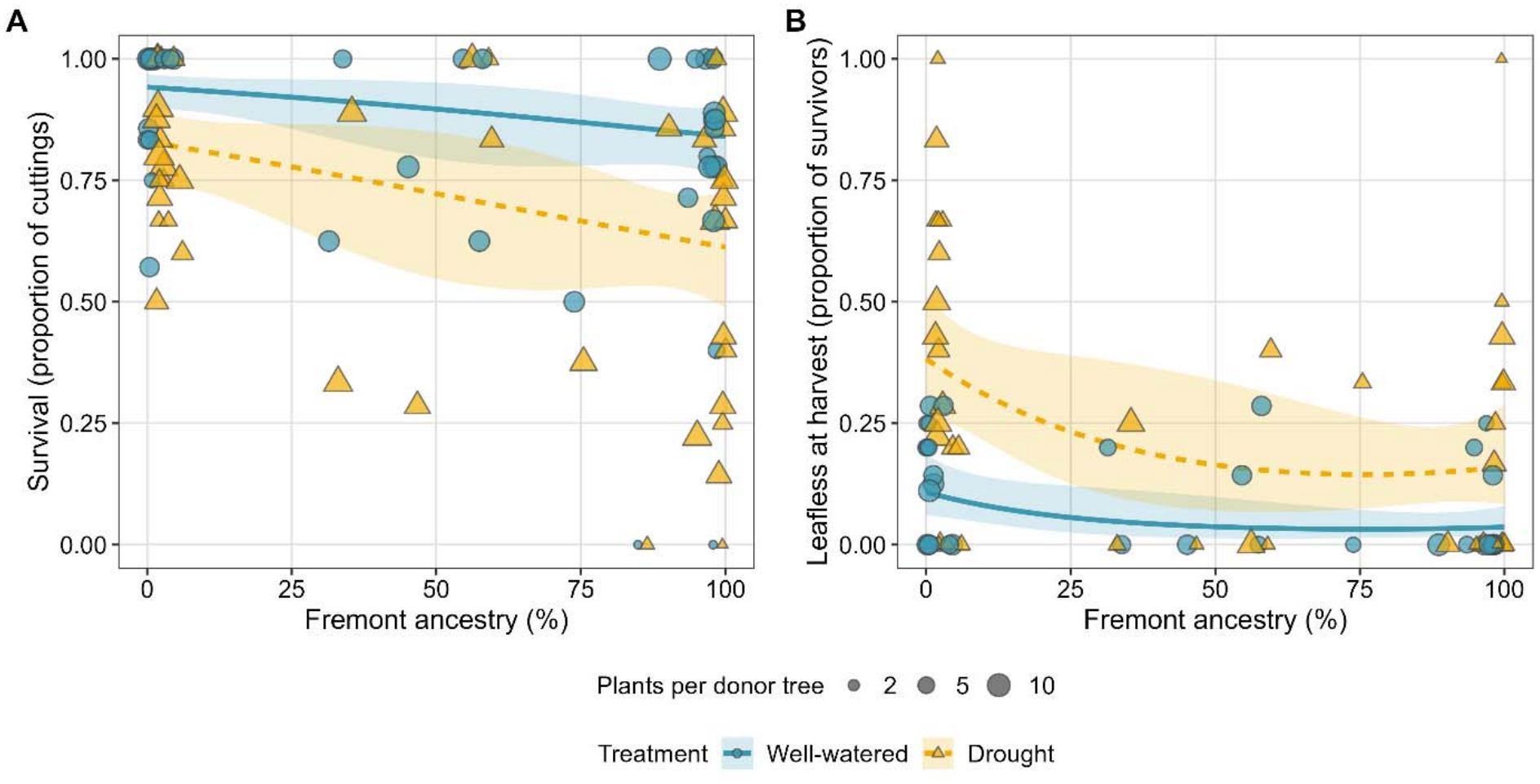
Survival and leaf retention of cottonwood cuttings along the Fremont ancestry gradient. (A) Proportion of cuttings that survived (n = 563 plants) and (B) proportion of survivors that were leafless at harvest (n = 425 plants) as a function of Fremont ancestry (%) under drought (yellow triangles, dashed lines) and well-watered (blue circles, solid lines) conditions. Points show the observed proportion for each donor tree within a watering treatment, with point size proportional to the number of plants. Lines show predictions with 95% confidence bands from binomial generalized linear mixed models, averaged over covariates. The ancestry × drought terms were not significant and were dropped. (A) Survival declined with Fremont ancestry (β = –0.0112, z = –3.14, P = 0.002) and was lower under drought (β = –1.205, z = –5.04, P < 0.001). (B) Drought raised the odds of being leafless at harvest (odds ratio = 5.1, z = 5.21, P < 0.001), and these odds declined with Fremont ancestry (z = –2.68, P = 0.007).

Drought raised the odds that a plant had no leaves at harvest about fivefold (odds ratio [OR] = 5.1, z = 5.21, P < 0.001; Figure 1B), and these odds were lower with more Fremont ancestry (OR = 0.89 per 10 percentage points, z = –2.68, P = 0.007; P = 0.059 when plants examined for colonization were excluded). Leafless plants were most common among narrowleaf plants under drought (37.5%, compared with 11.3% of well-watered narrowleaf plants, 20.4% of Fremont plants under drought, and 3.3% of well-watered Fremont plants; Figure 1B). Plants with predominantly narrowleaf ancestry were also the most likely to survive drought (Figure 1A).

New stem biomass declined with increasing Fremont ancestry, most steeply toward Fremont (linear term: β = –0.00524, t = **–**4.56, df = 37.5, P < 0.001; quadratic term: β = **–** 0.000145, t = **–**2.30, df = 31.6, P = 0.028; Figure 2A). Drought did not interact with ancestry to affect new stem biomass (likelihood ratio test [LRT], χ² = 1.44, df = 2, P = 0.49). The fitted curve peaked at 31.9% Fremont ancestry, and the peak fell within the gradient in 92% of 2000 bootstrap draws (89% between 10% and 50% Fremont ancestry; the other 8% showed a steady decline). We treat this curvature cautiously. It was one of 28 quadratic terms we tested across models, of which 5 reached P < 0.05 (more than the 1.4 expected by chance alone), and it weakened without one Fremont plant with an unusually small new stem mass (0.001 g; P = 0.057 without it). The linear ancestry effects on new stem biomass, total new biomass, and the root:new-stem and leaf:new-stem ratios held when this plant was excluded (all P ≤ 0.023).

**Figure 2.**
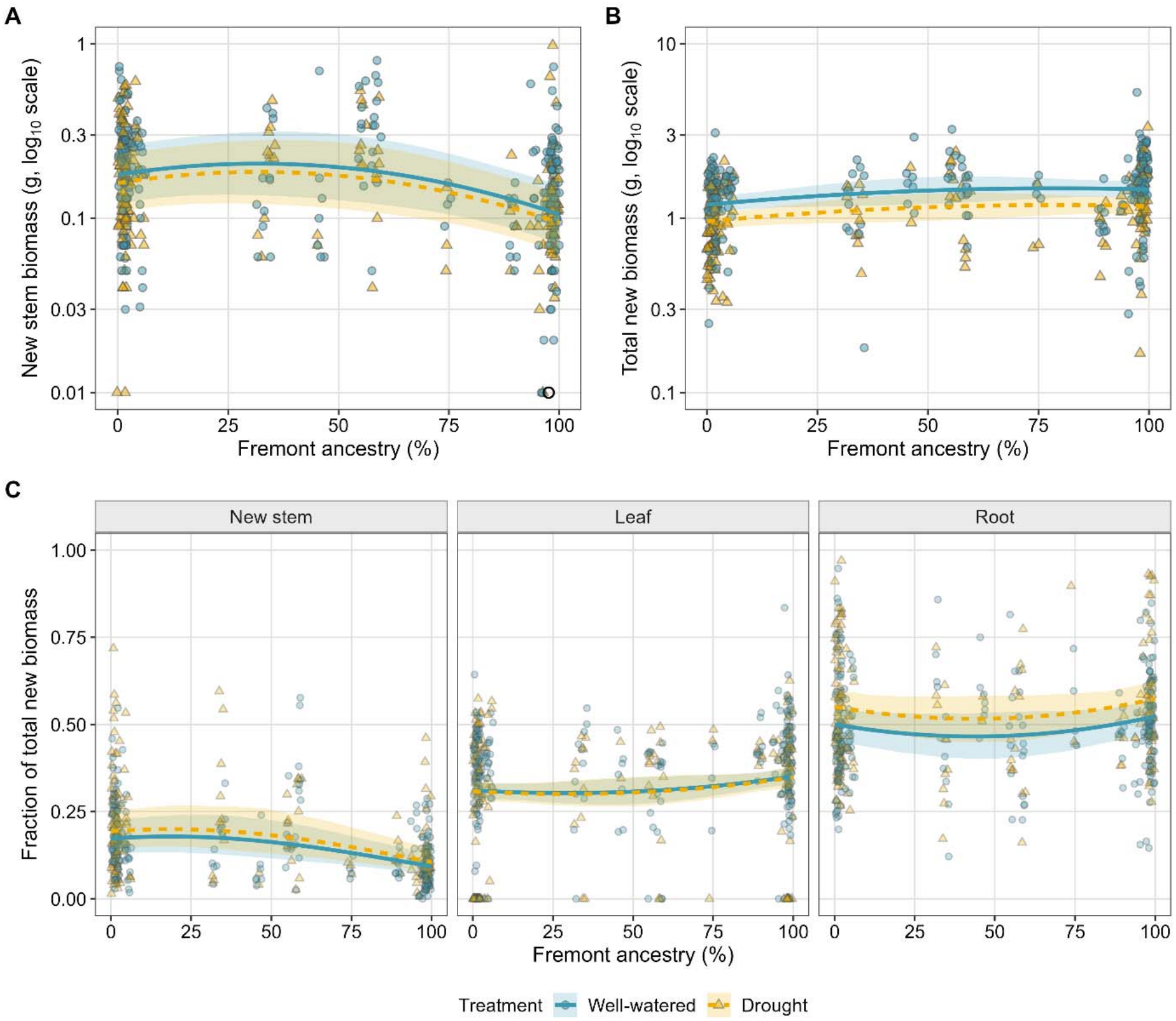
Growth and allocation of new biomass in cottonwood cuttings along the Fremont ancestry gradient under drought (yellow triangles, dashed lines) and well-watered (blue circles, solid lines) conditions. (A) New stem biomass (n = 425 plants) and (B) total new biomass of new stem, leaves, and roots (n = 414), both in g dry mass on a log axis. (C) Fractions of total new biomass in new stem, leaves, and roots (n = 414). Points show individual plants, jittered horizontally. One plant with 0.001 g new stem mass lies below the axis limit in A and is drawn on the axis edge as an open symbol. Lines show back-transformed predictions (geometric means) with 95% confidence bands from the reduced linear mixed models (A, B) and expected fractions with 95% intervals from ordered beta generalized linear mixed models (C). Because total new biomass changed little with ancestry (B), the decline in the fraction of new biomass in new stem (C) mirrors the decline in new stem mass (A); C shows where that growth went instead. Root dry mass was estimated from fresh mass for plants whose roots were examined for colonization, and results with measured root mass only are given in Appendix S7. New stem biomass declined with Fremont ancestry (linear β = –0.00524, t = –4.56, df = 37.5, P < 0.001; quadratic β = – 0.000145, t = –2.30, df = 31.6, P = 0.028), total new biomass did not decline and rose slightly when root mass was estimated (linear β = 0.00201, t = 2.52, df = 39.3, P = 0.016; measured root mass only, P = 0.25), and the fraction in new stem fell with Fremont ancestry (β = –0.00712, z = –6.64, P < 0.001). Drought reduced total new biomass (β = –0.220, t = –5.27, df = 382.8, P < 0.001) but did not change the root:new-stem ratio (P = 0.84).

Plants with predominantly Fremont ancestry shifted new growth away from stems without producing less overall biomass. The fraction of new biomass in stems fell with Fremont ancestry (β = –0.00712, z = –6.64, P < 0.001; Figure 2C), and the ratio of root to new stem mass rose by about 8% per 10 percentage points of Fremont ancestry (β = 0.00767, t = 5.85, df = 39.2, P < 0.001; Appendix S7). Among plants that kept their leaves, the ratio of leaf to new stem mass rose by a similar amount (7.9% per 10 percentage points; β = 0.00759, t = 6.56, df = 35.8, P < 0.001), whereas root mass fraction did not change with ancestry (β = 0.000924, z = 0.93, P = 0.35; Appendix S7). Total new biomass did not decline with Fremont ancestry and instead increased slightly when root mass was estimated for all plants (β = 0.00201, t = 2.52, df = 39.3, P = 0.016) but not when only measured root mass was used (P = 0.25; Figure 2B). With measured root mass only, the ancestry effects on total new biomass and leaf mass fraction were no longer significant, whereas the ancestry effects on stem fraction and root:new-stem ratio were unchanged (Appendix S7).

Drought reduced total new biomass by 19.8% (β = **–**0.220, t = **–**5.27, df = 382.8, P < 0.001) but did not significantly reduce new stem biomass (β = –0.110, t = –1.75, df = 395.6, P = 0.081) or change the ratio of root to new stem mass (β = –0.0149, t = **–**0.20, df = 386.2, P = 0.84). Excluding leaves, drought reduced new stem plus root biomass by 12.0% (β = **–**0.128, t = **–**3.33, df = 378.2, P < 0.001). Drought increased the root:shoot ratio when leaves were counted as part of the shoots (β = 0.224, t = 3.25, df = 387.7, P = 0.001; Appendix S7), but this came from leaf loss rather than greater root growth. Among plants that kept their leaves, drought changed neither the ratio of root to new stem mass (×1.01, P = 0.92) nor the ratio of leaf to new stem mass (×1.03, P = 0.71), and the root:shoot increase held with root mass estimated from one pooled dry:fresh ratio (P = 0.004). No allocation response showed an ancestry × drought interaction (all P ≥ 0.13). The drought effects on survival, total new biomass, and leaf loss remained at P < 0.001 when tested against the approximate number of racks (about 80) rather than individual plants. Weighting the growth models by each plant’s predicted probability of survival changed the linear ancestry and drought estimates by 1–11% and did not change their significance, although the quadratic ancestry term for new stem biomass weakened (P = 0.050). The 15 survivors without a recorded new stem mass were spread evenly across treatments and ancestry.

Neither soil legacy nor inoculation improved survival or growth. Soil legacy did not affect survival (β = 0.235, z = 1.03, P = 0.30), new stem biomass (β = 0.0980, t = 1.58, df = 395, P = 0.12), total new biomass (β = 0.0755, t = 1.83, df = 383.4, P = 0.068), or leaf loss (β = – 0.178, z = –0.61, P = 0.54). Inoculation did not affect survival (inoculum, χ² = 3.77, P = 0.29; inoculum × drought, χ² = 2.52, P = 0.47) or new stem biomass (inoculum, F , . = 1.05, P = 0.37; inoculum × drought, F , . = 0.56, P = 0.64). For total new biomass, the inoculum × drought interaction was significant (F , . = 3.38, P = 0.018). Under well-watered conditions, AMF**-**inoculated plants produced 17% less total new biomass than controls (ratio = 0.83, 95% CI 0.70**–**0.99, t = **–**2.57, df = 372.4, P = 0.030, Dunnett-adjusted for the three inocula; 25% less with measured root mass only, P = 0.021), whereas no inoculum differed from controls under drought. Neither AMF difference remained significant after Holm correction across all 18 inoculum-versus-control contrasts we tested (P = 0.18 and P = 0.13).

### Host ancestry predicts EMF colonization, and drought does not affect colonization

Host cross type explained 14.0% of the variance in the three colonization measures together (PERMANOVA, F , = 4.86, P = 0.002; n = 65 narrowleaf, F hybrid, and Fremont plants, with the 13 backcross plants left out; continuous ancestry with all 78 plants, R² = 12.5%, F , = 10.93, P < 0.001). Because EMF colonization spanned a much wider range of percent colonization than AMF and DSE colonization, this result mainly reflects EMF. Drought did not affect colonization (R² = 0.2%, F , = 0.12, P = 0.93; Appendix S3), and neither did soil legacy (R² = 1.0%, F , = 0.68, P = 0.45). Soil legacy reached P < 0.05 only in specifications that included the 13 backcross plants and did not account for inoculum (for example, continuous ancestry with all 78 plants, P = 0.030), and adding inoculum as a covariate, or restricting permutations to within inoculum treatments, removed it (P = 0.06**–**0.12). We could not separate a soil legacy effect from inoculum.

Of the three fungal guilds measured, only EMF colonization varied with ancestry.

Predicted EMF colonization fell from 40.1% (95% CI 36.6–43.5%) at 0% Fremont ancestry to 27.6% (95% CI 24.2–31.1%) at 100% (slope –0.124 percentage points per 1% Fremont ancestry). This is a decline of about 12 percentage points, or 31% in relative terms. Colonization by EMF declined more steeply with Fremont ancestry than AMF colonization (difference in ancestry slopes averaged over watering treatments: β = –0.135, t = –3.71, df = 209.5, P < 0.001; Figure 3). This difference remained significant when control plants were excluded (n = 57; β = – 0.144, t = –3.51, df = 155, P < 0.001; Appendix S4). The slope difference held with within-plant correlation among fungal types modeled (t = –3.15, df = 180, P = 0.002). Because the genotype and plant variance components were estimated at zero, we confirmed the EMF ancestry slope with Kenward-Roger degrees of freedom (t = –4.71, df = 142, P < 0.001) and with one mean per genotype (β = –0.155, t = –4.60, df = 35, P < 0.001). With inoculum as a fixed effect crossed with fungal type rather than a random intercept, the EMF ancestry slope was nearly identical (β = –0.121, t = –4.87, df = 207.2, P < 0.001). On all 165 EMF-scored plants, the decline was stronger (β = –0.143, t = –5.93, df = 34.2, P < 0.001) and did not differ between watering treatments (ancestry × drought, β = 0.0589, t = 1.32, df = 146.8, P = 0.19). It was also present in uninoculated control plants (n = 43; β = –0.153, t = –2.74, df = 37, P = 0.009).

**Figure 3.**
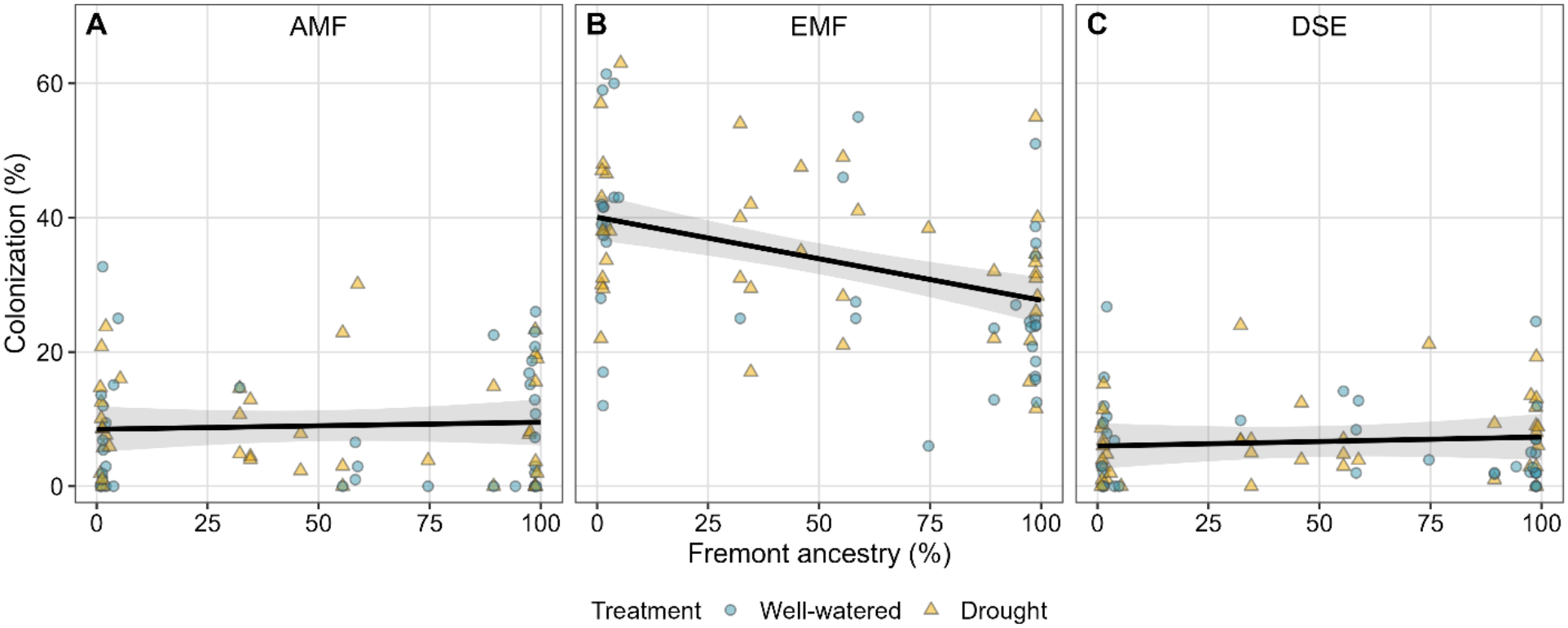
Root colonization (%) by arbuscular mycorrhizal fungi (AMF), ectomycorrhizal fungi (EMF), and dark septate endophytes (DSEs) as a function of Fremont ancestry (%) in cottonwood cuttings (n = 78 plants from 37 donor-tree genotypes). Each panel shows one guild, and points show individual plants by watering treatment (blue circles, well-watered; yellow triangles, drought). Lines show predictions with 95% confidence bands from the colonization linear mixed model, averaged over treatments and covariates. Colonization by EMF declined with Fremont ancestry (difference between EMF and AMF ancestry slopes averaged over watering treatments, t = –3.71, df = 209.5, P < 0.001; slope = –0.124 per 1% Fremont ancestry, t = –4.80, df = 215.6, P < 0.001), whereas AMF (slope = 0.011, t = 0.42, df = 215.6, P = 0.68) and DSE (slope = 0.013, t = 0.49, df = 215.6, P = 0.62) colonization showed no relationship with ancestry.

### Drought does not consistently change how EMF colonization relates to stem growth

Drought did not consistently change how colonization related to new stem biomass. The EMF × drought interaction was significant among the 77 plants scored for all three guilds (β = – 0.444, t = –2.84, df = 57.3, P = 0.006; Appendix S4), but not across all 161 EMF-scored survivors (β = –0.228, t = –1.74, df = 144.8, P = 0.084), for total new biomass (P = 0.059), or for the ratio of root to new stem mass (P = 0.11). The negative EMF slope under drought was also not significant without the plant with the largest new stem mass (P = 0.16), although the interaction itself remained significant (P = 0.048). Neither AMF × drought (P = 0.53) nor DSE × drought (P = 0.91) was significant (Appendix S4).

### 4Drought lowers stomatal conductance in an exploratory subsample

Stomatal conductance was measured on 205 plants and analyzed for 203, but measurement dates were confounded with watering treatment and ancestry because only the 17/22 September pair of dates included plants from both watering treatments (Appendix S5). We therefore treat conductance as exploratory and report only the comparison within those dates. Among the 56 plants measured on 17 and 22 September, drought reduced conductance by 33.9% (95% CI 16.2–47.8%; t = –3.43, df = 45.5, P = 0.001). Ancestry effects, leaf-surface results, the model using all dates, and tests against EMF colonization and root mass fraction are in Appendix S5.

## DISCUSSION

During establishment, host ancestry predicted survival, how plants divided new growth among stems, leaves, and roots, and EMF colonization. Drought acted mainly through survival, total growth, and leaf retention. No ancestry effect differed detectably between watering treatments. Together, these results tie aboveground growth to belowground allocation and root symbionts in a perennial restoration species, and the ties followed the ancestry gradient more than the water supply.

### Ancestry effects on survival and growth allocation were similar under both watering treatments

For Q1, we found no evidence that F hybrids outperformed their parental species because survival did not peak at intermediate ancestry even under drought. This suggests that the heterosis predicted under environmental stress (see Introduction) was not a major factor in this experiment, although with only nine hybrid donor trees (four F ) our power to detect an intermediate peak was limited. New stem biomass had a fitted peak at 32% Fremont ancestry, closer to narrowleaf than to the F midpoint, which we treat cautiously because it weakened without a single plant and was one of many quadratic terms we tested. Because cross types were derived from ancestry rather than an independent pedigree or heterozygosity measure, we did not test heterozygosity-linked effects directly (Gay et al., 2008; Szulkin et al., 2010; Walker et al., 2021). Such effects can be large in cottonwoods. For example, after beaver felling, specific leaf area (a productivity proxy) roughly doubled and salicortin concentration (defensive chemistry) roughly tripled from the most homozygous to the most heterozygous Fremont cottonwoods (Walker et al., 2021). Heterozygosity estimated directly from the microsatellite genotypes could test for such effects in future work.

Within *Populus*, evidence for heterosis under stress depends on stress severity and on the traits measured. Scull et al. (2025) found that *Populus* hybrids do not outperform parents in survival in a common garden trial of plants from six hybrid zones, paralleling our finding of no heterosis-like (non-linear) pattern in survival with ancestry. Hord et al. (2025) also found that F hybrids did not differ from either parental species in survival or biomass in a long-term common garden, whereas Hultine et al. (2020) found F -type trees had significantly lower average mortality (4%) than either parental species in a field survey after a 2002 drought, suggesting heterosis may emerge under extreme conditions or under multiple stressors such as both drought and heat.

For Q2, ancestry changed how new growth was divided, whereas drought mainly reduced the amount of new growth and caused leaf abscission in some plants. Plants with predominantly Fremont ancestry produced less new stem biomass but not less total new biomass because their new growth moved away from stems and mainly toward leaves, while root growth kept pace with total growth. Ancestry thus reshaped the aboveground plant, moving growth from stems to leaves, while the root fraction held steady. If cuttings are graded by shoot height in the nursery or at planting, stock with predominantly Fremont ancestry could be undervalued despite its total new growth being at least as large as that of predominantly narrowleaf cuttings. Because the ratio of root to new stem mass also rose with Fremont ancestry, shoot size predicted root growth differently along the ancestry gradient. Moreover, ancestry should be considered when aboveground traits of cottonwood stock are used to infer belowground ones, including when grading planting stock.

A rise in root:shoot ratio under drought is often interpreted as greater investment below ground (Poorter et al., 2012). In our experiment, drought did not shift allocation among plants that kept their leaves, and the higher ratio came from plants that shed all their leaves. Under drought, 37.5% of surviving narrowleaf plants were leafless at harvest, compared with 20.4% of Fremont plants, and predominantly narrowleaf plants were also the most likely to survive drought. Moreover, we did not detect higher investment in the roots of these plants under drought, but we did find higher survival among narrowleaf plants despite higher rates of leaf loss. Leaf retention also varies within species, where warm-adapted Fremont cottonwood populations retained more leaves than cool-adapted populations when well-watered, but this difference narrowed under drought (Seeley et al., 2025). Our drought lasted nine weeks, which may have been too short for root allocation to change, whereas shedding leaves reduces water loss immediately and can be reversed if a plant has the reserves to regrow them (Miller, 1986; Pallardy and Rhoads, 1997).

### Host ancestry predicts EMF colonization

Partly consistent with our Q3 prediction, we found that EMF colonization declined with Fremont ancestry. However, contrary to our prediction that drier conditions would favor AMF colonization, drought treatment did not influence colonization patterns (Appendix S3). The ancestry pattern mirrors field observations by Lamit et al. (2021), who found a marginal trend toward higher EMF colonization in narrowleaf compared with Fremont trees, with hybrids intermediate, within a riparian hybrid zone.

Gehring et al. (2006) found that environmental stress (particularly soil moisture) was the major determinant of mycorrhizal colonization in field-grown cottonwoods, with drier conditions favoring AMF. One explanation is that our nine-week drought (within a 12-week experiment) was too short to shift colonization. Another is that host genetic effects outweigh drought effects on colonization at early life stages. In *P. angustifolia* seedlings, temperature affected the formation of symbioses with AMF and EMF more than a mild drought did (Kilpeläinen et al., 2020). Our drought treatment reduced survival, total new biomass, and stomatal conductance, so while it imposed stress, the intensity of the drought is difficult to compare to conditions in these other studies. Markovchick et al. (2024) found that inoculation tripled first-year survival of planted cottonwoods in tamarisk-legacy soil but reduced it in soil without tamarisk history, and by the second year benefited only trees matched to the inoculum source, so a longer experiment might reveal effects that a nine-week drought within 12 weeks could not.

### Ectomycorrhizal colonization and stem growth under drought

For Q4, we found no consistent evidence that drought changes how root fungi relate to growth. The EMF × drought interaction was significant among the 77 plants scored for all three guilds and remained so without the most influential plant, but it was not significant across all 161 EMF-scored survivors (the negative EMF slope under drought was not significant without that plant), and AMF and DSE colonization showed no such interaction. The clearer pattern is that EMF colonization tracked host ancestry rather than water supply, which suggests that host genotype, more than water supply, shaped EMF colonization at establishment.

### Implications for riparian restoration

Our results have practical implications for nursery propagation and early establishment of cottonwood cuttings. Fremont ancestry lowered the odds of survival by a similar amount in both watering treatments, but because drought lowered survival overall, the difference in survival was larger under drought. Predicted survival was 94% for narrowleaf-ancestry and 84% for Fremont-ancestry cuttings when well-watered, but 83% and 61% under drought. Moreover, in our experiment, Fremont-ancestry cuttings under drought were predicted to lose about two in five cuttings, compared with one in six when well-watered or for narrowleaf-ancestry cuttings under drought. In relative terms, narrowleaf- rather than Fremont-ancestry stock would raise survival over the experiment by about 12% when well-watered and 35% under drought. Narrowleaf-ancestry cuttings also produced more new stem growth. Because these ancestry effects did not differ detectably between watering treatments, they are not limited to dry years, and their cost in lost cuttings grows when drought lowers survival. Recording which donor tree each cutting came from and its ancestry would let programs that propagate cuttings from hybrid zones match planting stock to the conditions expected at a site, now and under projected climates. Even where genotyping is not feasible, labeling cuttings by donor tree lets programs link outplanting success to source trees and determine their ancestry later. This recommendation is consistent with calls to base sourcing decisions on genetic evidence as well as geographic proximity (Bock and Markovchick, 2023; Markovchick et al., 2023; Beck et al., 2025).

Because our greenhouse imposed no heat stress, the higher survival of predominantly narrowleaf plants should not be read as a reason to favor narrowleaf ancestry at all sites. At hot sites, Fremont genotypes from warm climates cool their leaves effectively and may be at an advantage (Posch et al., 2024). That cooling depends on transpiration, so Fremont cottonwoods may trade hydraulic safety for cooler leaves, and a drought without heat, like ours, tests only one side of that trade-off (Blasini et al., 2022; Moran et al., 2023). Where drought without extreme heat is the main risk, stock with predominantly narrowleaf ancestry may establish best, with hybrids intermediate rather than superior (72% predicted survival under drought at 50% Fremont ancestry).

Restoration practitioners are increasingly interested in microbial inocula to improve outplanting success, but adding inocula cultured from field soil did not improve survival or new stem biomass in either watering treatment of this experiment. Neither inoculation nor higher colonization should therefore be assumed to improve drought performance, and inoculation benefits more generally depend on plant functional type and environmental context (Neuenkamp et al., 2019). Sterilized tamarisk-legacy soil likewise had no detectable effect on survival or growth, although sterilization tested only chemical and structural legacies of tamarisk, not the reduced ectomycorrhizal inoculum and colonization reported for cottonwoods growing near tamarisk (Meinhardt and Gehring, 2012).

Our plants were cuttings from mature trees, so these results may not transfer to seedlings or older plants. Juvenile and mature cottonwoods differ in resistance traits and phytochemistry (Kearsley and Whitham, 1989, 1998; Rehill et al., 2006), and mycorrhizal abundance can shift with plant age in *Populus* (Nash et al., 2025). The parental species also establish differently in nature. Fremont cottonwoods recruit mainly from seed after floods and rely heavily on groundwater (Stromberg et al., 1996; Mahoney and Rood, 1998; Shafroth et al., 1998, 2000; Hultine et al., 2010), whereas narrowleaf cottonwoods often occupy higher-elevation reaches and spread clonally (Rood et al., 1994; Gom and Rood, 1999; Schweitzer et al., 2002; Hultine et al., 2020). Moreover, cuttings may resemble the natural establishment route of narrowleaf more closely than that of Fremont. Our results speak most directly to establishment, which is a major demographic bottleneck for cottonwoods and the stage that nursery and planting decisions shape (Rood et al., 2003, 2005).

## CONCLUSIONS

In cottonwood cuttings, Fremont ancestry was associated with lower survival, lower EMF colonization, and less allocation of new growth to stems without less total new growth in both watering treatments. Drought reduced survival and total growth and caused leaf loss, which was most common in the predominantly narrowleaf plants that survived drought best, consistent with leaf shedding as a drought response. Root:shoot ratios increased under drought only through leaf loss, so they should not be read as greater root investment without accounting for shed leaves.

Drought did not consistently change how root fungi related to growth. For restoration with cuttings, recording donor-tree ancestry would let programs match stock to site conditions. In our experiment, narrowleaf- rather than Fremont-ancestry stock raised predicted survival by 10 percentage points when well-watered and by 22 percentage points under drought. Field studies are needed to determine how ancestry interacts with site temperature and elevation, to improve restoration of southwestern riparian habitats.

## Acknowledgments

The authors thank Adair Patterson and Nick Quayle for help in the greenhouse. Funding was provided by the National Science Foundation (NSF) MacroSystems grant DEB-2017877 awarded to GJA, TGW, CAG, and CED as well as NSF DEB-1340856 awarded to KRH. The authors also thank the Lucking Family Professorship (CAG and BMB), the ARCS Foundation (BMB), the Presidential Fellowship Program at NAU (BMB), the Arizona Mushroom Society (BMB), the Support for Graduate Students program at NAU (BMB), and the American Association of University Women’s American Dissertation Fellowship (BMB).

## Author Contributions

Author contributions are reported using the CRediT (Contributor Roles Taxonomy) framework. B.M.B.: Data curation; Formal analysis; Investigation; Methodology; Software; Validation; Visualization; Writing – original draft; Writing – review & editing. E.A.S.: Conceptualization; Investigation; Data curation; Writing – review & editing. M.S.: Investigation; Writing – review & editing. H.F.C.: Data curation; Investigation; Writing – review & editing. A.K.: Data curation; Investigation; Writing – review & editing. G.J.A.: Funding acquisition; Project administration; Writing – review & editing. K.R.H.: Funding acquisition; Project administration; Writing – review & editing. C.E.D.: Funding acquisition; Project administration; Writing – review & editing. T.G.W.: Funding acquisition; Investigation; Methodology; Project administration; Writing – review & editing. C.A.G.: Conceptualization; Funding acquisition; Investigation; Methodology; Project administration; Supervision; Writing – review & editing.

## Data Availability Statement

All data and R code supporting the findings of this study are archived on Zenodo (https://doi.org/10.5281/zenodo.24697070) and available on GitHub (https://github.com/beabock/bock-cottonwood-drought-ancestry-2027).

Additional supporting information may be found online in the Supporting Information section at the end of the article. Appendix S1. Map of the six source populations. Appendix S2. Root colonization by inoculum treatment. Appendix S3. Root colonization by watering treatment.

Appendix S4. Main colonization analyses repeated without control plants, and new stem biomass in relation to colonization and drought. Appendix S5. Stomatal conductance in relation to Fremont ancestry and drought. Appendix S6. Analyses and numbers of plants in each analysis.

Appendix S7. Allocation of new growth and leaf loss in relation to Fremont ancestry and drought.

