## Appendix S1 for "Hybrid ancestry predicts survival, growth allocation, and ectomycorrhizal colonization of cottonwood cuttings under drought and well-watered conditions"

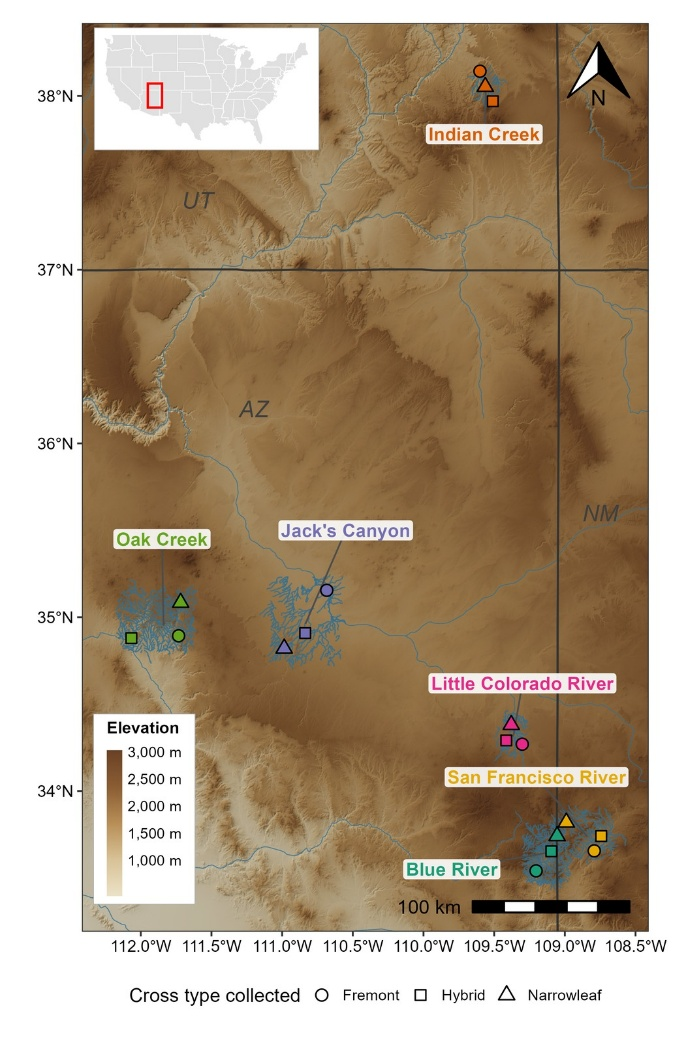

Appendix S1. Map of the six source populations from which Populus fremontii × P. angustifolia cuttings were collected, spanning an elevational gradient of approximately 1104 to 2184 m in southeastern Utah, Arizona, and western New Mexico (see Materials and Methods). Table S1.1 gives the number of donor trees of each cross type, cuttings, and the elevation range in each population, and Table S1.2 gives the coordinates, elevation, and collection dates of each collection point. Symbol positions are offset slightly where collection points overlapped so that every point is visible (maximum offset 9.6 km, 0.09°); true coordinates are given in Table S1.2.

| **Population** | **State** | **Code** | **Narrowleaf** | **Backcross narrowleaf** | **F₁ hybrid** | **Backcross Fremont** | **Fremont** | **Donor trees** | **Cuttings** | **Elevation (m)** |
| --- | --- | --- | --- | --- | --- | --- | --- | --- | --- | --- |
| Blue River | Arizona | BR | 3 | 0 | 0 | 2 | 1 | 6 | 78 | 1592–1973 |
| Indian Creek | Utah | IC | 2 | 0 | 1 | 0 | 5 | 8 | 88 | 1628–1689 |
| Jack's Canyon | Arizona | JC | 4 | 0 | 0 | 0 | 3 | 7 | 94 | 1464–1740 |
| Little Colorado River | Arizona | LC | 2 | 0 | 2 | 0 | 2 | 6 | 88 | 1808–1860 |
| Oak Creek | Arizona | OC | 5 | 1 | 0 | 0 | 4 | 10 | 130 | 1104–2019 |
| San Francisco River | New Mexico | SF | 2 | 1 | 1 | 1 | 1 | 6 | 96 | 1725–2184 |
| Total |  |  | 18 | 2 | 4 | 3 | 16 | 43 | 574 | 1104–2184 |

Table S1.1. Donor trees of each cross type, cuttings, and elevation range for the six source populations of Populus fremontii, P. angustifolia, and their hybrids. Cross types follow the Q cutoffs of Scull et al. (2025).

| **Population** | **State** | **Cross type collected** | **Genotypes collected** | **Collection dates** | **Latitude (°N)** | **Longitude (°W)** | **Elevation (m)** |
| --- | --- | --- | --- | --- | --- | --- | --- |
| Indian Creek | Utah | Fremont | 10 | 3–6 Mar 2021 | 38.06973 | 109.56520 | 1628 |
|  |  | Hybrid | 10 |  | 38.04775 | 109.55385 | 1688 |
|  |  | Narrowleaf | 10 |  | 38.04657 | 109.55407 | 1689 |
| Oak Creek | Arizona | Fremont | 11 | 9–11 Feb 2021 | 34.89338 | 111.73243 | 1357 |
|  |  | Hybrid | 10 |  | 34.88003 | 112.06647 | 1104 |
|  |  | Narrowleaf | 11 |  | 35.08402 | 111.71790 | 2019 |
| Jack's Canyon | Arizona | Fremont | 10 | 17–19 Feb 2021 | 35.15505 | 110.68423 | 1464 |
|  |  | Hybrid | 10 |  | 34.90892 | 110.83690 | 1611 |
|  |  | Narrowleaf | 20 |  | 34.82095 | 110.98537 | 1740 |
| Little Colorado River | Arizona | Fremont | 10 | 2–4 Feb 2021 | 34.28753 | 109.35497 | 1857 |
|  |  | Hybrid | 10 |  | 34.28758 | 109.35512 | 1860 |
|  |  | Narrowleaf | 10 |  | 34.36720 | 109.38460 | 1808 |
| Blue River | Arizona | Fremont | 10 | 1–4 Dec 2020 | 33.54072 | 109.20357 | 1592 |
|  |  | Hybrid | 10 |  | 33.66282 | 109.09097 | 1821 |
|  |  | Narrowleaf | 10 |  | 33.73312 | 109.05813 | 1973 |
| San Francisco River | New Mexico | Fremont | 10 | 12–15 Jan 2021 | 33.67980 | 108.77813 | 1725 |
|  |  | Hybrid | 10 |  | 33.71702 | 108.75657 | 1752 |
|  |  | Narrowleaf | 10 |  | 33.81822 | 108.99068 | 2184 |

Table S1.2. Collection points for each population and cross type, with the number of genotypes collected, collection dates, coordinates, and elevation.
