## Appendix S2 for "Hybrid ancestry predicts survival, growth allocation, and ectomycorrhizal colonization of cottonwood cuttings under drought and well-watered conditions"

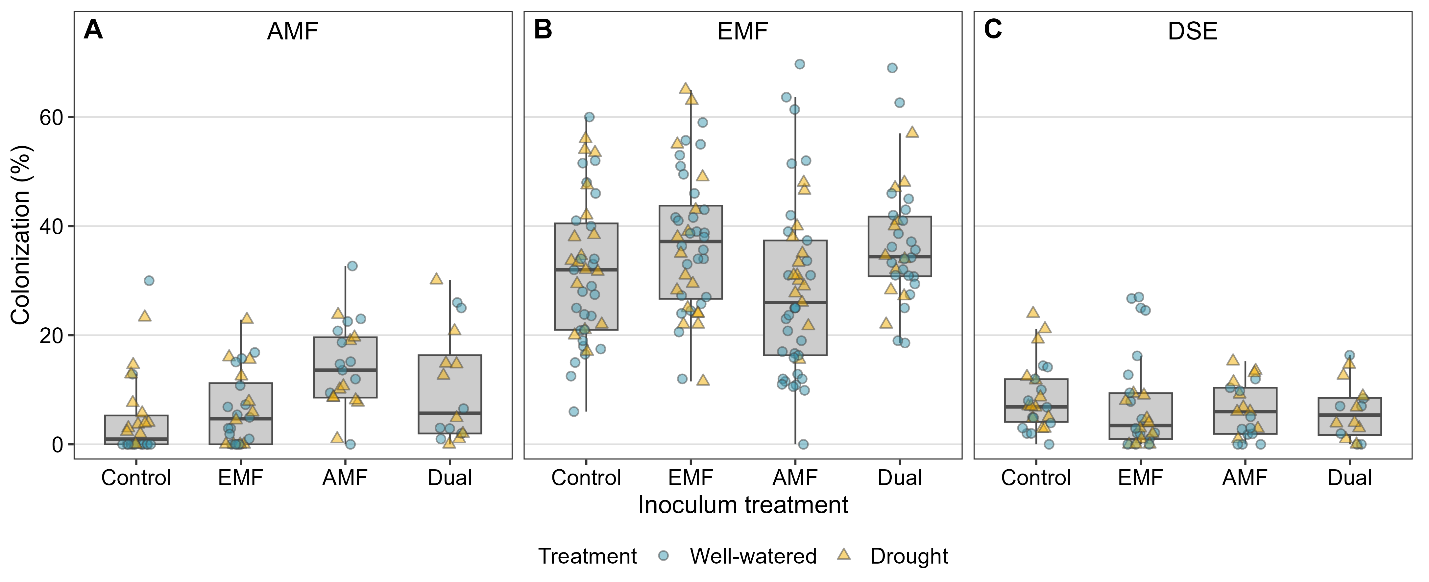

Appendix S2. Root colonization (%) by arbuscular mycorrhizal fungi (AMF), ectomycorrhizal fungi (EMF), and dark septate endophytes (DSEs) across inoculum treatments (control, EMF, AMF, dual). Inocula were created following Meinhardt and Gehring (2012), using AMF cultured on *Allium porrum* and *Tagetes patula* and EMF cultured on *Pinus ponderosa*. Background colonization was present in all treatments. Boxes show the median and interquartile range (IQR), whiskers extend to 1.5 × IQR, and points show individual plants (blue circles, well-watered; yellow triangles, drought). Panels A-C show AMF, EMF, and DSE. Each plant is shown for every guild it was scored for (AMF and DSE n = 91, EMF n = 166). In a linear mixed model with random intercepts for population, donor-tree genotype, and plant, inoculum affected colonization (F₃,₂₈₅ = 2.96, P = 0.033), and the effect differed among fungal guilds (inoculum × fungal type F₆,₃₀₈ = 3.84, P = 0.001). Soil legacy had no effect (F₁,₃₁₉ = 0.28, P = 0.60). Denominator df are Satterthwaite approximations.
