## Appendix S3 for "Hybrid ancestry predicts survival, growth allocation, and ectomycorrhizal colonization of cottonwood cuttings under drought and well-watered conditions"

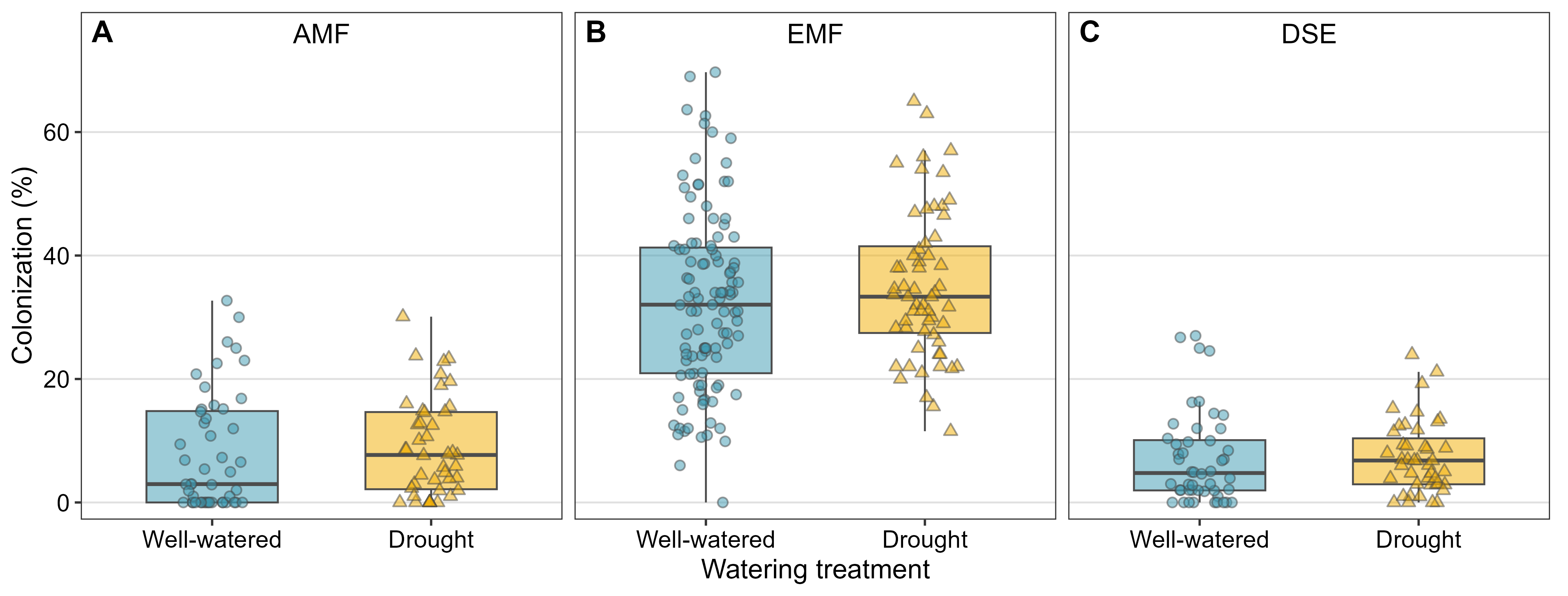

Appendix S3. Root colonization (%) by arbuscular mycorrhizal fungi (AMF), ectomycorrhizal fungi (EMF), and dark septate endophytes (DSEs) by watering treatment. Boxes show the median and interquartile range (IQR), whiskers extend to 1.5 × IQR, and points show individual plants (blue circles, well-watered; yellow triangles, drought). Panels A-C show AMF, EMF, and DSE. Colonization structure did not differ between watering treatments (PERMANOVA with whole-genotype permutations, F₁,₅₅ = 0.12, P = 0.93; 999 tree-level permutations, P = 0.99).
