## Appendix S4 for "Hybrid ancestry predicts survival, growth allocation, and ectomycorrhizal colonization of cottonwood cuttings under drought and well-watered conditions"

| **Analysis** | **Test** | **n, all** | **n, inoc.** | **All plants** | **Inoculated plants only** | **Sig. change** | **Sign change** | **Concl. change** |
| --- | --- | --- | --- | --- | --- | --- | --- | --- |
| Colonization LMM | EMF − AMF ancestry slope, averaged over watering | 78 | 57 | β = –0.135, t = –3.71, df = 209.5, P < 0.001 | β = –0.144, t = –3.51, df = 155, P < 0.001 | No | No | No |
|  | EMF − AMF ancestry slope, well-watered plants | 78 | 57 | β = –0.171, t = –3.51, df = 209.5, P < 0.001 | β = –0.157, t = –2.94, df = 155, P = 0.004 | No | No | No |
|  | EMF − AMF ancestry slope, drought plants | 78 | 57 | β = –0.0991, t = –1.90, df = 209.5, P = 0.059 | β = –0.131, t = –2.15, df = 155, P = 0.033 | Yes | No | Yes |
|  | Change in EMF − AMF slope with drought (ancestry × fungal type × drought) | 78 | 57 | β = 0.0718, t = 1.03, df = 209.5, P = 0.305 | β = 0.0261, t = 0.33, df = 155, P = 0.744 | No | No | No |
| Colonization-biomass LMM | EMF × drought | 77 | 57 | β = –0.444, t = –2.84, df = 57.3, P = 0.006 | β = –0.525, t = –2.40, df = 39.8, P = 0.021 | No | No | No |
|  | AMF × drought | 77 | 57 | β = –0.0916, t = –0.64, df = 47, P = 0.526 | β = –0.0632, t = –0.31, df = 35.9, P = 0.755 | No | No | No |
|  | DSE × drought | 77 | 57 | β = –0.0178, t = –0.11, df = 53.1, P = 0.914 | β = 0.0916, t = 0.33, df = 37.6, P = 0.745 | No | Yes | No |
| PERMANOVA (genotype-level permutations) | Cross type (narrowleaf, F₁ hybrid, Fremont) | 65 | 50 | R² = 14.0%, F = 4.86, df = 2, 55, P = 0.002 | R² = 14.8%, F = 3.90, df = 2, 40, P = 0.003 | No | - | No |
|  | Continuous Fremont ancestry | 78 | 57 | R² = 12.5%, F = 10.93, df = 1, 69, P < 0.001 | R² = 14.5%, F = 9.27, df = 1, 48, P < 0.001 | No | - | No |

Appendix S4. Main colonization analyses repeated without control plants, and new stem biomass in relation to root colonization and drought (Figure S4.1). The table compares results from all scored plants with those from inoculated plants only (n = 57) for the difference between EMF and AMF ancestry slopes in the colonization model, the EMF, AMF, and DSE × drought interactions in the colonization-biomass model, and the cross type and continuous-ancestry PERMANOVAs of colonization structure with genotype-level permutations. The EMF minus AMF slope difference is shown averaged over watering treatments, within each watering treatment, and as the test of whether it changed with drought. Sig. change marks a test with P < 0.05 in one analysis and not the other, and Concl. change marks a change in significance or a significant reversal of sign.

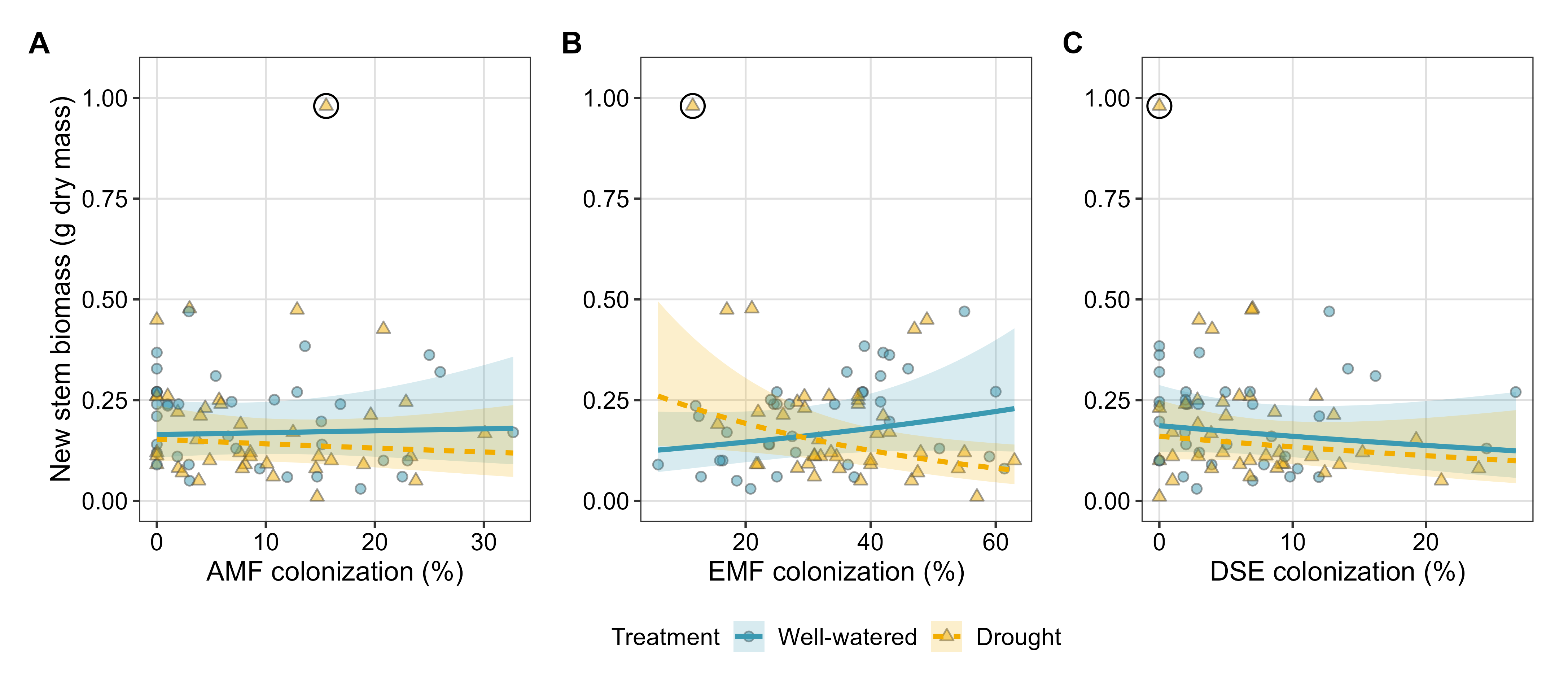

Figure S4.1. New stem biomass (g dry mass) of cottonwood cuttings as a function of root colonization (%) by arbuscular mycorrhizal fungi (AMF), ectomycorrhizal fungi (EMF), and dark septate endophytes (DSEs) under drought (yellow triangles, dashed lines) and well-watered (blue circles, solid lines) conditions (n = 77 plants). Points show individual plants; the circled drought plant (0.98 g new stem mass) had the largest influence on the drought slope but did not meet our outlier or influence criteria. Lines show back-transformed predictions (geometric means) with 95% confidence bands from one linear mixed model on log biomass that included all three colonization variables × drought. Each panel varies one fungal guild while holding the other two guilds and the covariates at their means. The EMF × drought interaction was significant in these 77 plants (β = –0.444 per SD of EMF colonization, 13.8 percentage points, t = –2.84, df = 57.3, P = 0.006) but not across all 161 EMF-scored survivors (P = 0.084). The AMF × drought (P = 0.53) and DSE × drought (P = 0.91) interactions were not significant.
