## Appendix S5 for "Hybrid ancestry predicts survival, growth allocation, and ectomycorrhizal colonization of cottonwood cuttings under drought and well-watered conditions"

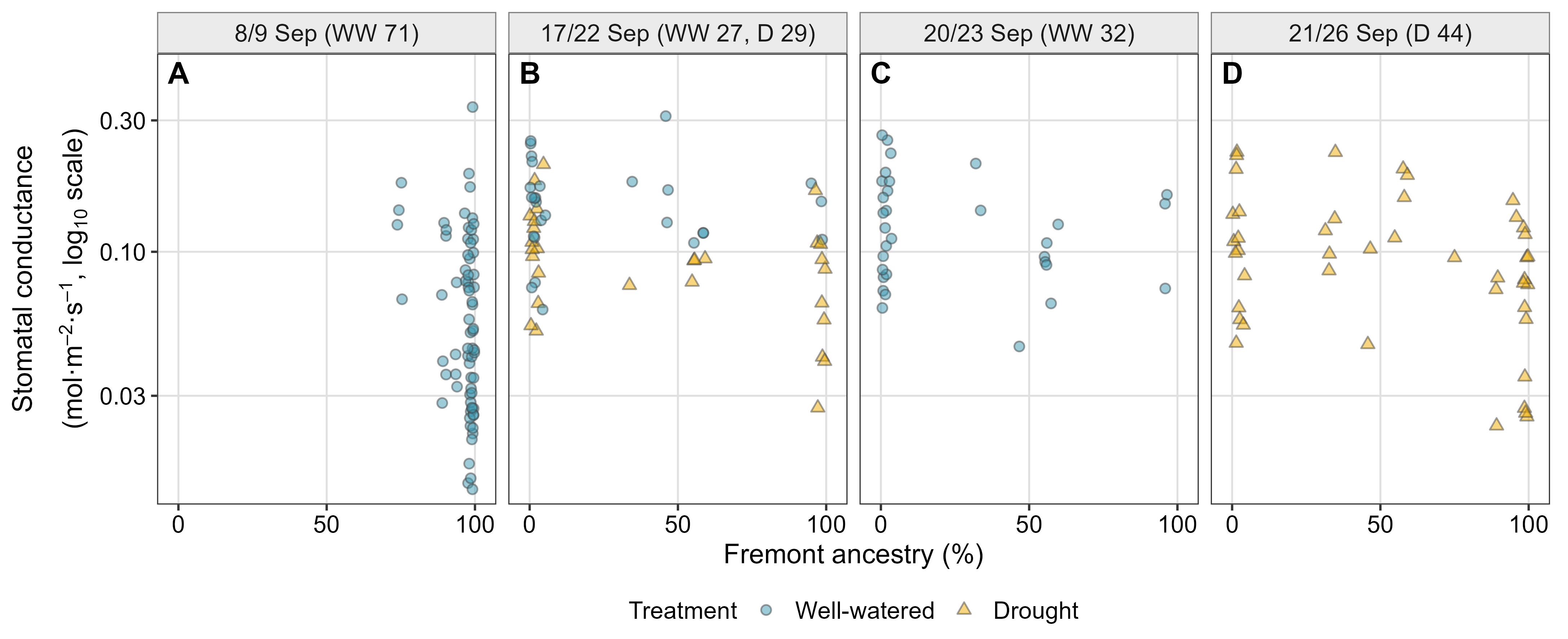

Appendix S5. Whole-leaf stomatal conductance (gsw, mol·m⁻²·s⁻¹) of cottonwood cuttings under drought and well-watered conditions, measured on 205 plants and analyzed for 203 plants from 41 donor-tree genotypes, spanning all inoculation treatments. Plants were measured on four pairs of dates (8/9, 17/22, 20/23 and 21/26 September 2021), each with one reading at the end of a watering cycle and one after watering. Only the 17/22 September pair included plants from both watering treatments, and every plant measured on 8/9 September was well-watered and had more than 50% Fremont ancestry, so measurement date was confounded with watering treatment and ancestry. The model of record is a linear mixed model on log conductance for each plant and day, with the core model terms plus the pair of measurement dates and the reading phase as fixed effects and a random intercept for plant. In that model, drought reduced conductance by 39.5% (95% CI 13.8–57.5%; t = –2.79, df = 177.1, P = 0.006), and conductance declined with Fremont ancestry by 4.7% per 10 percentage points averaged over watering treatments (95% CI 1.1–8.2%; t = –2.51, df = 75.7, P = 0.014). The figure shows plant means by pair of measurement dates (circles, well-watered; triangles, drought), without fitted lines. Table S5.1 compares this model with the plant-mean model and with the 56 plants measured on 17 and 22 September, Table S5.2 gives the model for each leaf surface, Table S5.3 gives the tests against EMF colonization and root mass fraction, and Table S5.4 gives the number of plants by pair of dates, watering treatment, and ancestry tercile.

| **Term** | **Model of record: plant-day means (203 plants, 372 plant-days)** | **Plant means (203 plants)** | **Plants measured on 17 and 22 September (56 plants)** |
| --- | --- | --- | --- |
| Ancestry, averaged over watering (per 10 percentage points) | –4.7% per 10 percentage points (95% CI –8.2 to –1.1%), t = –2.51, df = 75.7, P = 0.014 | –6.2% per 10 percentage points (95% CI –8.8 to –3.4%), t = –4.36, df = 51.6, P < 0.001 | –2.8% per 10 percentage points (95% CI –6.5 to 1.1%), t = –1.42, df = 34.6, P = 0.165 |
| Drought, averaged over ancestry (at mean ancestry) | –39.5% (95% CI –57.5 to –13.8%), t = –2.79, df = 177.1, P = 0.006 | –7.2% (95% CI –20.6 to 8.6%), t = –0.93, df = 174.1, P = 0.354 | –33.9% (95% CI –47.8 to –16.2%), t = –3.43, df = 45.5, P = 0.001 |
| Drought at 0% Fremont ancestry | –42.9% (95% CI –59.5 to –19.5%), t = –3.19, df = 165, P = 0.002 | –27.7% (95% CI –43.8 to –7.2%), t = –2.54, df = 179, P = 0.012 | –28.4% (95% CI –46.4 to –4.4%), t = –2.26, df = 40.9, P = 0.029 |
| Drought at 50% Fremont ancestry | –40.0% (95% CI –56.9 to –16.5%), t = –3.02, df = 176.1, P = 0.003 | –10.5% (95% CI –23.5 to 4.7%), t = –1.38, df = 176, P = 0.169 | –36.2% (95% CI –51.3 to –16.3%), t = –3.25, df = 45.4, P = 0.002 |
| Drought at 100% Fremont ancestry | –37.0% (95% CI –62.6 to 6.3%), t = –1.73, df = 176.2, P = 0.085 | 11.0% (95% CI –11.6 to 39.3%), t = 0.90, df = 169.4, P = 0.372 | –43.1% (95% CI –65.7 to –5.4%), t = –2.17, df = 42.7, P = 0.035 |
| Linear ancestry (per 1%, well-watered) | β = –0.00532, t = –1.86, df = 122.6, P = 0.066 | β = –0.00851, t = –5.24, df = 71.7, P < 0.001 | β = –0.00169, t = –0.57, df = 38, P = 0.571 |
| Quadratic ancestry | β = –0.000137, t = –1.85, df = 37, P = 0.072 | β = –0.000157, t = –2.26, df = 36.6, P = 0.030 | β = –0.0000198, t = –0.26, df = 15.5, P = 0.795 |
| Ancestry × drought (reported, not interpreted) | β = 0.000993, t = 0.33, df = 177.9, P = 0.741 | β = 0.00429, t = 2.33, df = 174.1, P = 0.021 | β = –0.00229, t = –0.72, df = 45.3, P = 0.476 |
| Reading after watering vs. end of cycle | β = –0.0385, t = –0.67, df = 185.1, P = 0.507 | - | - |
| Dates 17/22 vs. 8/9 September | β = 0.435, t = 1.75, df = 151.8, P = 0.082 | - | - |
| Dates 20/23 vs. 8/9 September | β = 0.241, t = 0.98, df = 158.9, P = 0.329 | - | - |
| Dates 21/26 vs. 8/9 September | β = 0.603, t = 2.09, df = 169.2, P = 0.038 | - | - |

Table S5.1. Whole-leaf stomatal conductance (log scale) in the model of record (one mean per plant and day, with reading phase and pair of dates as fixed effects and a random intercept for plant), the plant-mean model, and the plant-mean model fit only to plants measured on 17 and 22 September. Ancestry and drought effects are percent changes in conductance; drought effects averaged over ancestry are at the mean ancestry of the plants in each model (58.4% Fremont for the 203 plants, 34.6% for the 56 plants). Coefficients are on the log scale; the quadratic term is centered at 50%. Date contrasts are relative to 8/9 September. All three fits were singular (a random-effect variance was estimated at zero). - , term not in the model.

| **Surface** | **Plants (observations)** | **Ancestry, averaged over watering (per 10 percentage points)** | **Drought, averaged over ancestry** | **Ancestry × drought (reported, not interpreted)** |
| --- | --- | --- | --- | --- |
| Adaxial | 203 (372) | –10.0% per 10 percentage points (95% CI –13.7 to –6.1%), t = –4.91, df = 77.2, P < 0.001 | –36.6% (95% CI –56.9 to –6.6%), t = –2.30, df = 177.2, P = 0.022 | β = 0.00290, t = 0.88, df = 178.7, P = 0.379 |
| Abaxial | 202 (366) | 12.3% per 10 percentage points (95% CI 5.5 to 19.5%), t = 3.64, df = 66.3, P < 0.001 | –35.6% (95% CI –61.6 to 7.9%), t = –1.67, df = 169.7, P = 0.097 | β = –0.00427, t = –0.96, df = 175.8, P = 0.338 |
| Adaxial minus abaxial, joint model | 203 (738) | Difference in ancestry slope: β = –0.0207, t = –16.89, df = 360.8, P < 0.001 | - | - |

Table S5.2. Stomatal conductance (log scale) of each leaf surface, from reading-level models with the same terms as the model of record in Table S5.1, and the difference in ancestry slope between surfaces from a joint model of both surfaces.

| **Predictor** | **Pair of dates as covariate** | **Plants** | **Effect on conductance** | **Interaction with drought** |
| --- | --- | --- | --- | --- |
| EMF colonization (per 10 percentage points) | No | 71 | β = –0.0459, t = –0.84, df = 60, P = 0.404; –4.5% change in conductance (95% CI –14.2 to 6.3%) | β = 0.124, t = 1.17, df = 59, P = 0.247 |
| EMF colonization (per 10 percentage points) | Yes | 71 | β = –0.0484, t = –0.88, df = 57, P = 0.385; –4.7% change in conductance (95% CI –14.5 to 6.2%) | β = 0.130, t = 1.19, df = 56, P = 0.239 |
| Root mass fraction (per 0.1; root mass estimated) | No | 70 | β = –0.00108, t = –0.02, df = 59, P = 0.981; –0.1% change in conductance (95% CI –8.8 to 9.4%) | β = –0.100, t = –1.11, df = 58, P = 0.270 |
| Root mass fraction (per 0.1; root mass estimated) | Yes | 70 | β = –0.0237, t = –0.49, df = 56, P = 0.629; –2.3% change in conductance (95% CI –11.2 to 7.4%) | β = –0.0735, t = –0.79, df = 55, P = 0.432 |

Table S5.3. Whole-leaf stomatal conductance (log of plant means) in relation to EMF colonization (per 10 percentage points) and root mass fraction (per 0.1; root mass estimated for these plants), with the core conductance terms, with and without the pair of measurement dates as a covariate. The interaction with drought was tested in a separate model.

| **Pair of dates** | **Watering** | **Fremont ancestry ≤ 32.2%** | **32.2–97.9%** | **> 97.9%** | **Total** |
| --- | --- | --- | --- | --- | --- |
| 8/9 Sep | Well-watered | 0 | 23 | 48 | 71 |
| 8/9 Sep | Drought | 0 | 0 | 0 | 0 |
| 17/22 Sep | Well-watered | 17 | 8 | 2 | 27 |
| 17/22 Sep | Drought | 14 | 9 | 6 | 29 |
| 20/23 Sep | Well-watered | 21 | 11 | 0 | 32 |
| 20/23 Sep | Drought | 0 | 0 | 0 | 0 |
| 21/26 Sep | Well-watered | 0 | 0 | 0 | 0 |
| 21/26 Sep | Drought | 17 | 15 | 12 | 44 |

Table S5.4. Number of plants measured for stomatal conductance by pair of measurement dates, watering treatment, and Fremont ancestry tercile.
