## Appendix S6 for "Hybrid ancestry predicts survival, growth allocation, and ectomycorrhizal colonization of cottonwood cuttings under drought and well-watered conditions"

Appendix S6. Analyses and sample sizes. Table S6.1 lists each analysis and how it departs from the core model described in Materials and Methods, and Table S6.2 gives the number of plants in each analysis and the reasons plants were excluded.

| **Analysis (response)** | **Family** | **Terms beyond or instead of the core model** | **Random intercepts** | **n** | **Reported in** |
| --- | --- | --- | --- | --- | --- |
| Survival | Binomial GLMM | Population as a fixed effect | Genotype | 563 | Figure 1A |
| No leaves at harvest | Binomial GLMM | None | Population, genotype | 425 (253) | Figure 1B; Appendix S7 |
| New stem biomass (log) | LMM | None | Population, genotype | 425 | Figure 2A |
| Total new biomass (log) | LMM | None | Population, genotype | 414 (242) | Figure 2B; Appendix S7 |
| Stem, leaf, and root mass fractions | Ordered beta GLMM | None; each fraction fit separately | Population, genotype | 414 (242) | Figure 2C; Appendix S7 |
| Root:new-stem and root:shoot ratios (log) | LMM | None | Population, genotype | 414 (242) | Appendix S7 |
| Root:new-stem and leaf:new-stem ratios (log), plants with leaves | LMM | None | Population, genotype | 348 (177) | Appendix S7 |
| Inoculation (survival; new stem biomass; total new biomass) | As above | Inoculum × drought added to the reduced models (likelihood ratio test for survival, F tests for the LMMs); Dunnett-type contrasts with the control within each watering treatment | As above | 563; 425; 414 (242) | Results |
| Colonization structure (AMF, EMF, DSE) | PERMANOVA, Euclidean | Cross type (or continuous ancestry), drought, soil legacy, and population as fixed terms | None; permutations restricted to the design | 65 (78) | Results; Appendices S3, S4 |
| Colonization (AMF, EMF, DSE) | LMM | Ancestry × fungal type × drought; initial cutting diameter × fungal type; inoculum random instead of fixed | Population, genotype, inoculum, plant | 78 | Figure 3; Appendix S4 |
| New stem biomass (log), total new biomass (log), root:new-stem ratio (log) versus colonization | LMM | AMF, EMF, and DSE (z-scored) × drought; no ancestry × drought | Population, genotype | 77 | Appendix S4 |
| Stomatal conductance (log, plant-day) | LMM | Linear ancestry × drought only; date pair; reading phase | Population, genotype, plant | 203 (56) | Results; Appendix S5 |
| Stomatal conductance (log, plant mean) versus EMF colonization or root mass fraction | LMM | EMF colonization or root mass fraction; linear ancestry × drought only; date pair | Population, genotype | 71 (70) | Appendix S5 |
| Colonization by inoculum (AMF, EMF, DSE; Appendix S2) | LMM | Inoculum × fungal type; drought, linear ancestry, initial cutting diameter, and soil legacy as covariates | Population, genotype, plant | 166 (EMF); 91 (AMF, DSE) | Appendix S2 |
| EMF colonization, all EMF-scored plants | LMM | EMF only; linear ancestry × drought; inoculum random instead of fixed | Population, genotype, inoculum | 165 | Results |
| EMF colonization, control plants only | LMM | EMF only; linear ancestry × drought; no inoculum term | Population, genotype | 43 | Results |
| New stem biomass (log) versus EMF colonization, all EMF-scored survivors | LMM | EMF (z-scored) × drought; no ancestry × drought | Population, genotype | 161 | Results; Appendix S4 |

Table S6.1. Analyses and how each departs from the core model. The core model has fixed effects of percent Fremont ancestry (linear and quadratic) × drought, initial cutting diameter, inoculum category, and soil legacy, and random intercepts for population and donor-tree genotype within population. n is the number of plants analyzed; values in parentheses are for the refit with measured root mass only (allocation, leaf loss, and inoculation), the continuous-ancestry test (PERMANOVA), the 17/22 September subset (conductance), or root mass fraction (conductance versus root traits). Table S6.2 gives reasons for exclusions. GLMM, generalized linear mixed model; LMM, linear mixed model.

| Analysis | Model | Eligible plants | Plants analyzed | Excluded | Reasons for exclusion (plants) |
| --- | --- | --- | --- | --- | --- |
| Survival | Binomial GLMM | All cuttings (574) | 563 | 11 | Survival status missing (8); Initial cutting diameter missing (3) |
| New stem biomass | LMM | All cuttings (574) | 425 | 149 | Died or survival status missing (133); Survivor without new stem mass (15); Initial cutting diameter missing (1) |
| Allocation (a) estimated root mass | See Appendix S7 | Harvested survivors (426) | 414 | 12 | Root mass missing (scored: no fresh mass; unscored: no dry mass) (11); Initial cutting diameter missing (1) |
| Allocation (b) measured root mass only | See Appendix S7 | Harvested survivors (426) | 242 | 184 | Colonization-scored (root subsample removed) (172); Root dry mass missing (11); Initial cutting diameter missing (1) |
| Leaf loss | Binomial GLMM | Harvested survivors (426) | 425 | 1 | Initial cutting diameter missing (1) |
| Colonization | LMM | All cuttings (574) | 78 | 496 | Not scored for all three guilds (496) |
| Colonization-biomass | LMM | Plants with all three guilds scored (78) | 77 | 1 | No new stem mass (1) |
| Conductance, whole leaf | LMM | Plants with porometer readings (205) | 203 | 2 | Non-positive mean (cannot be logged) (1), leaving 204 with a positive mean; Initial cutting diameter missing (1) |
| Conductance, adaxial | LMM | Plants in the whole-leaf model (203) | 203 | 0 | None; 372 of 373 plant-day means used (non-positive adaxial plant-day mean (1)) |
| Conductance, abaxial | LMM | Plants in the whole-leaf model (203) | 202 | 1 | Non-positive abaxial mean on every measurement day (1); 366 of 373 plant-day means used |
| Leaf loss, measured root mass only | Binomial GLMM | Harvested survivors (426) | 253 | 173 | Colonization-scored (root subsample removed) (172); Initial cutting diameter missing (1) |
| Allocation log-ratios, plants with leaves (a) | LMM | Allocation (a) (414) | 348 | 66 | No leaves at harvest (66) |
| Allocation log-ratios, plants with leaves (b) | LMM | Allocation (b) (242) | 177 | 65 | No leaves at harvest (65) |
| PERMANOVA, cross type | PERMANOVA | Plants with all three guilds scored (78) | 65 | 13 | Backcross to narrowleaf (7); Backcross to Fremont (6) |
| PERMANOVA, continuous ancestry | PERMANOVA | Plants with all three guilds scored (78) | 78 | 0 |  |
| Colonization and PERMANOVA, inoculated plants only (Appendix S4) | LMM; PERMANOVA | Plants with all three guilds scored (78) | 57 | 21 | Control inoculum (21); cross type PERMANOVA: 50 of the 65 focal plants |
| Conductance, whole leaf, plant-day model of record | LMM | Plants in the whole-leaf model (203) | 203 | 0 | None; 372 of 373 plant-day means used (non-positive plant-day mean (1)) |
| Conductance, plants measured on 17 and 22 September | LMM | Plants in the whole-leaf model (203) | 56 | 147 | Measured on another pair of dates (147) |
| Conductance vs. EMF colonization | LMM | Plants in the whole-leaf model (203) | 71 | 132 | Not scored for all three guilds (132) |
| Conductance vs. root mass fraction | LMM | Plants in the whole-leaf model (203) | 70 | 133 | Not scored for all three guilds (132); No root mass fraction (1) |
| EMF colonization vs. ancestry, all EMF-scored plants | LMM | Plants scored for EMF (166) | 165 | 1 | Initial cutting diameter missing (1) |
| New stem biomass vs. EMF colonization, EMF-scored survivors | LMM | Plants scored for EMF (166) | 161 | 5 | Died or survival status missing (2); Survivor without new stem mass (3) |
| EMF colonization vs. ancestry, control plants only | LMM | Plants scored for EMF (166) | 43 | 123 | Inoculated (AMF, EMF, or dual) (123) |

Table S6.2. Numbers of plants in each analysis. For each model, the table gives the pool of eligible plants, the number of plants analyzed, and the number excluded with reasons. Of 574 cuttings, 441 were alive at the end of the experiment, 125 had died, and 8 had no recorded survival status; 426 survivors had a recorded new stem mass. All three fungal guilds were scored on 78 plants, EMF alone on 88, and AMF and DSEs alone on 13.
