## Appendix S7 for "Hybrid ancestry predicts survival, growth allocation, and ectomycorrhizal colonization of cottonwood cuttings under drought and well-watered conditions"

| **Response** | **Model** | **Term** | **n** | **Estimated root mass** | **n** | **Measured root mass only** | **Sig. change** | **Sign change** | **Concl. change** |
| --- | --- | --- | --- | --- | --- | --- | --- | --- | --- |
| Total new biomass (log) | LMM | Ancestry × drought (likelihood ratio test, 2 df) | 414 | χ²(2) = 0.11, P = 0.947 | 242 | χ²(2) = 0.24, P = 0.888 | No | - | No |
|  |  | Linear ancestry | 414 | β = 0.00201, t = 2.52, df = 39.3, P = 0.016 | 242 | β = 0.00120, t = 1.16, df = 45.2, P = 0.253 | Yes | No | Yes |
|  |  | Quadratic ancestry | 414 | β = –0.0000346, t = –0.83, df = 36.2, P = 0.413 | 242 | β = –0.0000682, t = –1.37, df = 33.4, P = 0.181 | No | No | No |
|  |  | Drought | 414 | β = –0.220, t = –5.27, df = 382.8, P < 0.001 | 242 | β = –0.266, t = –4.45, df = 218.3, P < 0.001 | No | No | No |
| Stem mass fraction | Ordered beta GLMM | Ancestry × drought (likelihood ratio test, 2 df) | 414 | χ²(2) = 1.81, P = 0.405 | 242 | χ²(2) = 1.57, P = 0.455 | No | - | No |
|  |  | Linear ancestry | 414 | β = –0.00712, z = –6.64, P < 0.001 | 242 | β = –0.00703, z = –5.15, P < 0.001 | No | No | No |
|  |  | Quadratic ancestry | 414 | β = –0.000113, z = –1.95, P = 0.052 | 242 | β = –0.0000844, z = –1.24, P = 0.214 | No | No | No |
|  |  | Drought | 414 | β = 0.138, z = 2.31, P = 0.021 | 242 | β = 0.156, z = 1.97, P = 0.048 | No | No | No |
| Leaf mass fraction | Ordered beta GLMM | Ancestry × drought (likelihood ratio test, 2 df) | 414 | χ²(2) = 0.43, P = 0.807 | 242 | χ²(2) = 2.31, P = 0.314 | No | - | No |
|  |  | Linear ancestry | 414 | β = 0.00159, z = 2.16, P = 0.031 | 242 | β = 0.00140, z = 1.59, P = 0.113 | Yes | No | Yes |
|  |  | Quadratic ancestry | 414 | β = 0.0000381, z = 1.02, P = 0.308 | 242 | β = 0.00000830, z = 0.21, P = 0.835 | No | No | No |
|  |  | Drought | 414 | β = –0.0113, z = –0.24, P = 0.808 | 242 | β = –0.124, z = –1.89, P = 0.059 | No | No | No |
| Root mass fraction | Ordered beta GLMM | Ancestry × drought (likelihood ratio test, 2 df) | 414 | χ²(2) = 3.11, P = 0.212 | 242 | χ²(2) = 4.00, P = 0.135 | No | - | No |
|  |  | Linear ancestry | 414 | β = 0.000924, z = 0.93, P = 0.351 | 242 | β = 0.00161, z = 1.35, P = 0.176 | No | No | No |
|  |  | Quadratic ancestry | 414 | β = 0.0000730, z = 1.37, P = 0.171 | 242 | β = 0.000126, z = 2.17, P = 0.030 | Yes | No | Yes |
|  |  | Drought | 414 | β = 0.203, z = 3.36, P < 0.001 | 242 | β = 0.370, z = 4.24, P < 0.001 | No | No | No |
| Root:shoot ratio (log) | LMM | Ancestry × drought (likelihood ratio test, 2 df) | 414 | χ²(2) = 2.97, P = 0.226 | 242 | χ²(2) = 3.91, P = 0.142 | No | - | No |
|  |  | Linear ancestry | 414 | β = 0.00104, t = 0.92, df = 39.5, P = 0.365 | 242 | β = 0.00185, t = 1.30, df = 35.9, P = 0.204 | No | No | No |
|  |  | Quadratic ancestry | 414 | β = 0.0000826, t = 1.35, df = 34.1, P = 0.186 | 242 | β = 0.000143, t = 2.04, df = 23.6, P = 0.053 | No | No | No |
|  |  | Drought | 414 | β = 0.224, t = 3.25, df = 387.7, P = 0.001 | 242 | β = 0.414, t = 4.07, df = 225.1, P < 0.001 | No | No | No |
| Root:new-stem ratio (log) | LMM | Ancestry × drought (likelihood ratio test, 2 df) | 414 | χ²(2) = 0.23, P = 0.890 | 242 | χ²(2) = 1.68, P = 0.432 | No | - | No |
|  |  | Linear ancestry | 414 | β = 0.00767, t = 5.85, df = 39.2, P < 0.001 | 242 | β = 0.00715, t = 4.44, df = 41.5, P < 0.001 | No | No | No |
|  |  | Quadratic ancestry | 414 | β = 0.000145, t = 2.03, df = 33, P = 0.051 | 242 | β = 0.000118, t = 1.41, df = 31.2, P = 0.168 | No | No | No |
|  |  | Drought | 414 | β = –0.0149, t = –0.20, df = 386.2, P = 0.844 | 242 | β = 0.0964, t = 1.04, df = 218.1, P = 0.302 | No | Yes | No |
| Root:new-stem ratio (log), plants with leaves | LMM | Ancestry × drought (likelihood ratio test, 2 df) | 348 | χ²(2) = 0.06, P = 0.969 | 177 | χ²(2) = 2.03, P = 0.363 | No | - | No |
|  |  | Linear ancestry | 348 | β = 0.00774, t = 5.32, df = 38.2, P < 0.001 | 177 | β = 0.00787, t = 4.05, df = 37.7, P < 0.001 | No | No | No |
|  |  | Drought | 348 | β = 0.00890, t = 0.10, df = 323.9, P = 0.918 | 177 | β = 0.124, t = 1.03, df = 158.9, P = 0.304 | No | No | No |
| Leaf:new-stem ratio (log), plants with leaves | LMM | Ancestry × drought (likelihood ratio test, 2 df) | 348 | χ²(2) = 0.50, P = 0.778 | 177 | χ²(2) = 1.81, P = 0.405 | No | - | No |
|  |  | Linear ancestry | 348 | β = 0.00759, t = 6.56, df = 35.8, P < 0.001 | 177 | β = 0.00683, t = 4.20, df = 31.4, P < 0.001 | No | No | No |
|  |  | Drought | 348 | β = 0.0306, t = 0.37, df = 329.4, P = 0.713 | 177 | β = 0.0434, t = 0.39, df = 162.1, P = 0.694 | No | No | No |
| No leaves at harvest (probability) | Binomial GLMM | Ancestry × drought (likelihood ratio test, 2 df) | 425 | χ²(2) = 3.27, P = 0.195 | 253 | χ²(2) = 2.29, P = 0.318 | No | - | No |
|  |  | Linear ancestry | 425 | β = –0.0117, z = –2.68, P = 0.007 | 253 | β = –0.00938, z = –1.88, P = 0.059 | Yes | No | Yes |
|  |  | Quadratic ancestry | 425 | β = 0.000225, z = 0.99, P = 0.323 | 253 | β = 0.000216, z = 0.89, P = 0.372 | No | No | No |
|  |  | Drought | 425 | β = 1.63, z = 5.21, P < 0.001 | 253 | β = 1.73, z = 5.02, P < 0.001 | No | No | No |

Appendix S7. Allocation of new growth and leaf loss in relation to Fremont ancestry and drought. For log total new biomass, the log ratio of root to new stem mass, the stem, leaf, and root mass fractions of total new biomass, the log root:shoot ratio, and the probability of having no leaves at harvest, the table gives likelihood ratio tests of the ancestry × drought interaction and reduced-model coefficients for linear and quadratic Fremont ancestry and drought. Results are shown with root dry mass estimated for plants whose roots were examined for colonization (n = 414 plants; leaf loss, n = 425) and with those plants excluded (n = 242; leaf loss, n = 253). Mass fractions were modeled with ordered beta generalized linear mixed models, leaf loss with a binomial generalized linear mixed model, and total new biomass and root:shoot ratio with linear mixed models, all with random intercepts for population and donor-tree genotype within population. Because the three mass fractions were modeled separately and need not sum to one, allocation in plants that kept their leaves was also analyzed as log ratios of root and leaf mass to new stem mass (n = 348 and 177), with complete leaf loss captured by the leaf loss model. Sig. change marks a test with P < 0.05 in one analysis and not the other, and Concl. change marks a change in significance or a significant reversal of sign.
